# Glia forms a hypoxia-responsive niche that coordinates tracheal remodelling and neuroblast tumour growth

**DOI:** 10.64898/2026.12.13.773709

**Authors:** Paul Orih, Edel Alvarez-Ochoa, Qian Dong, Owen J Marshall, Louise Y Cheng

## Abstract

The *Drosophila* central nervous system (CNS) is supplied with oxygen by an elaborate tracheal network, but how oxygen availability is sensed and translated into growth cues within the brain tumour microenvironment remains unclear. Using *prospero (pros)*-deficient neuroblast tumours, we identify glial cells as a hypoxia-responsive niche that coordinates tracheal remodelling and tumour growth. Tumours trigger tracheal expansion via a glial Branchless - tracheal Breathless signalling axis, which is required for tumour growth but dispensable for wildtype brains. Despite increased tracheation, tumour-associated glia, rather than tumour itself, exhibit elevated activity of the hypoxia-inducible factor 1α orthologue Sima. Targeted DamID in cortex glia identifies the PDGF/VEGF receptor homologue Pvr as a Sima target, and a Sima -Pvr -ERK axis driven by tumour-derived Pvf1 promotes glial expansion and tumour growth. In contrast, excessive activation of the hypoxic response through Sima, increases reactive oxygen species (ROS) levels and inhibits tumour proliferation. Together, our findings identify a hypoxia-responsive glial niche that couples oxygen sensing to niche expansion and tumour growth.

## Introduction

The *Drosophila* central nervous system (CNS) is generated by neural stem cells (NSCs) called neuroblasts (NBs) giving rise to differentiated cell types such as neurons and glial cells (1–3) (Fig. 1A). Upon asymmetric division the majority of the NBs self-renew and give rise to an intermediate progenitor called the ganglion mother cell (GMC), which divides once to generate two neurons (4, 5). Transcription factors such as Prospero (Pros) promote GMC differentiation and restrict NB proliferative potential, thereby maintaining invariant NB numbers during CNS development. Loss of these pro-differentiation factors causes GMCs to revert to a NB-like state, generating tumours that evade the normal signals that promote the termination of neurogenesis (4). Previous studies have shown that NBs reside within a glial niche composed of cortex glial (CG), perineural glial (PG), and sub perineural glial (SPG) cells, which provide structural and trophic support during both neurogenesis and tumorigenesis (6–14) (Fig. 1B).

**Fig. 1.**
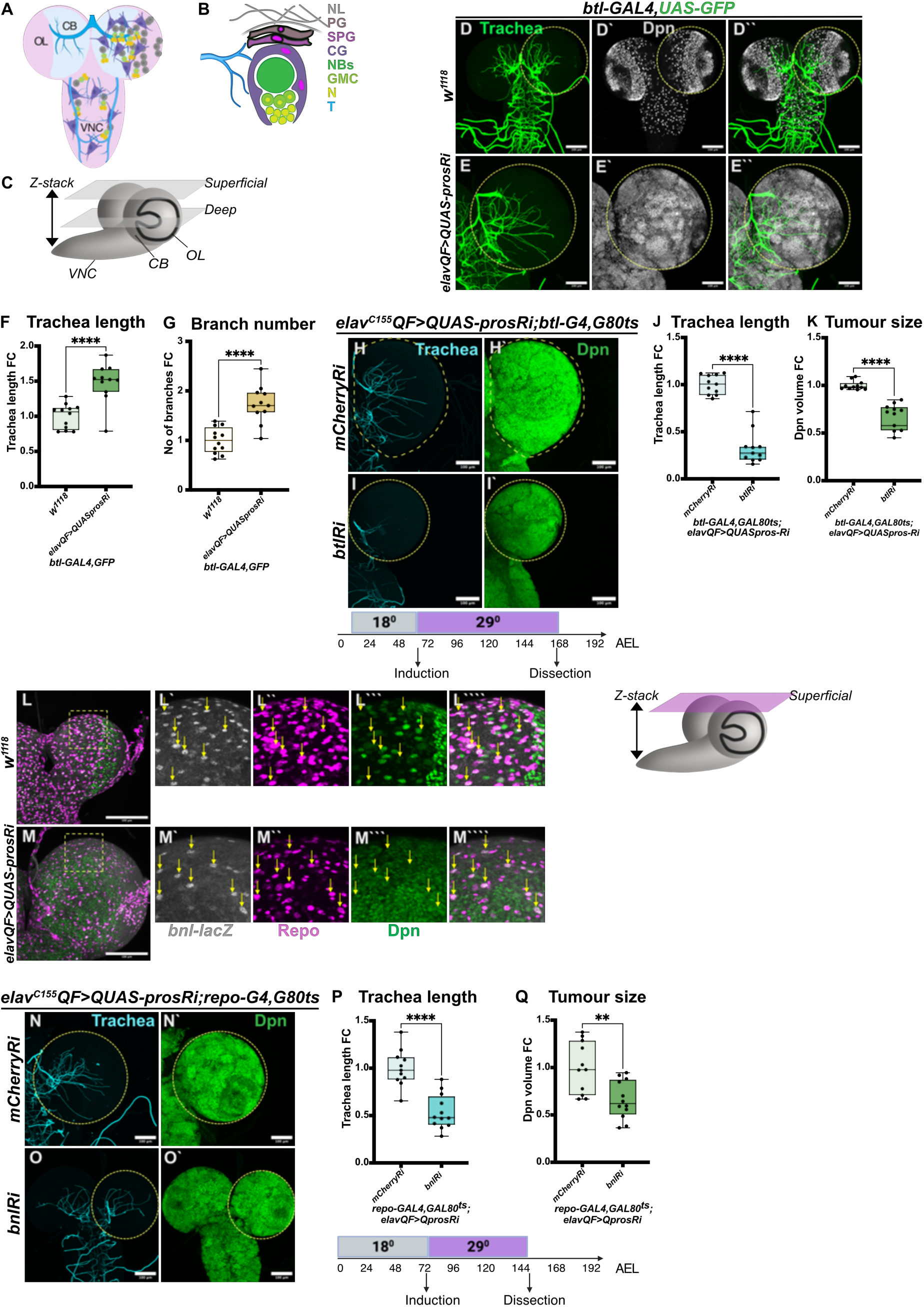
Pros-deficient NB tumours show increased tracheal expansion, and trachea Btl and glial Bnl support brain tumour growth. **(A)** Schematic representation of the *Drosophila* larval CNS, including central brain (CB), optic lobes (OL) and ventral nerve cord (VNC), populated by NBs, glia, neurons and trachea. **(B)** Schematic representation of the larval CNS neurogenic niche including the Neural lamella (NL), perineural glia (PG), subperineural glia (SPG), cortex glia (CG), ganglion mother cells (GMCs), neurons (N) and trachea (T) surrounding the NBs. **(C)** Schematic of the side view of the larval CNS, where images are taken from either superficial or deep sections. (**D-E``**) Representative maximum projection images of wildtype *w^1118^* brain and *elav^C155^QF>QUAS-pros^Ri^* tumour brains, showing trachea (green) and NB marker Dpn (grey). Brain lobes are outlined with yellow dashed lines in this and subsequent images. Scale bar = 100μm. (**F**) Quantification of total tracheal length (normalised to *w^1118^*) in each brain lobe of *w^1118^* and *elav^C155^QF>QUAS-pros^Ri^* brains (n = 12, 11). Unpaired t-test, (****) p<0.0001. **(G)** Quantification of the total number of tracheal branches (normalised to *w^1118^*) in each brain lobe of *w^1118^* and *elav^C155^QF>QUAS-pros^Ri^* brains (n=12, 11). Unpaired t-test, (****) p<0.0001. (**H-I**) Representative maximum-projection images of *elav^C155^QF>QUAS-pros^Ri^* tumour brains with *btl-GAL4* expression of *mCherry^Ri^*(H and H′) or *btl^Ri^* (I and I′), showing trachea (cyan) and Dpn (green). Scale bar = 100 μm. **(J)** Quantification of total tracheal length in *elav^C155^QF>QUAS-pros^Ri^* tumour brain under *btl-GAL4* expression of *btl^Ri^* (normalised to *mCherry^Ri^*) in H and I (n = 11, 11). Mann–Whitney test, (****) p < 0.0001. **(K)** Quantification of Dpn volume (tumour size) in *elav^C155^QF>QUAS-pros^Ri^* tumour brain under *btl-GAL4* expression of *btl^Ri^* (normalised to *mCherry^Ri^*) in H’ and I`(n = 11, 11). Welch’s t-test, (****) p < 0.0001. (**L-M**) Representative single superficial sections of *w^1118^* and *elav^C155^QF>QUAS-pros^Ri^* brains stained for *bnl*-lacZ (grey), Repo (magenta) and Dpn (green). Scale bar = 100 μm. **(L’–L’’’’, M’–M’’’’)** Zoomed-in images of the boxed areas in L–M, showing *bnl*-lacZ (grey), Repo (magenta) and Dpn (green). Arrows indicate Bnl^+^ Repo^+^ cells. **(N–O`)** Representative maximum-projection images of *elav^C155^QF>QUAS-pros^Ri^* with *repo-GAL4* expression of *mCherry^Ri^* (N and N’) or *bnl^Ri^*, (O and O`) showing trachea (cyan) and Dpn (green). Scale bar = 100 μm. **(P)** Quantification of total tracheal length in *elav^C155^QF>QUAS-pros^Ri^* with *repo-GAL4* expression of *bnl^Ri^* (normalised to *mCherry^Ri^*) (n = 11, 12). Welch’s t-test, (****) p < 0.0001. **(Q)** Quantification of Dpn volume (tumour size) in *elav^C155^QF>QUAS-pros^Ri^* with *repo-GAL4* expression of *bnl^Ri^* (normalised to *mCherry^Ri^*) (n = 11, 12). Welch’s t-test, (**) p < 0.01.

In addition to this glial niche, the *Drosophila* tracheal system, a branched network of oxygen-delivery tubes, supplies oxygen to the CNS (15, 16). These connections are established during development through the Fibroblast Growth Factor (FGF)/FGFR pathway(17). The *Drosophila* FGF-like ligand Branchless (Bnl), directs tracheal migration by activating the Breathless (Btl) receptor on tracheal cells. Tracheal cells have been shown to play instructive roles in promoting cycle re-entry of NBs at the beginning of larval neurogenesis, upstream of glial-derived signals (11). Therefore, in this context, the CNS tracheal network is an important component of the neurogenic niche that can both directly and indirectly influence NB proliferation via its interaction with glial cell. Unlike in the gut, innervation of the trachea in the brain is less homogeneous, and it has been previously proposed that the distance of cells from the trachea network may determine the hypoxic state of each cell types in the brain (18).

In mammals, tumour growth is accompanied by the alteration of the vasculature (19–22). Although structurally distinct from blood vessels, the *Drosophila* tracheal system fulfils an equivalent oxygen-delivery function and responds to hypoxia through mechanisms that closely parallel mammalian angiogenesis (23, 24). This evolutionary conservation provides a powerful model for investigating how oxygen-delivering cells influence tumour growth within the brain microenvironment. Beyond their role in oxygen delivery, tracheal cells in the adult *Drosophila* gut actively integrate signals from local and distant tissues to regulate intestinal homeostasis (25), regenerative responses (26, 27), and tumour progression (28). However, whether tracheal cells are involved in regulating brain tumorigenesis, and whether this involves communication with other cell types in the tumour microenvironment, remains unknown.

In this study, we investigated how the CNS tracheal network and oxygen-sensing mechanisms influence tumour growth in a *Drosophila* brain tumour model induced by loss of the differentiation factor Pros. We asked which cell types within the tumour microenvironment sense hypoxia, how this information is converted into niche remodelling and growth cues, and whether tumour-induced tracheal expansion is sufficient to relieve local oxygen stress. We show that *Pros*-deficient NB tumours remain hypoxic despite extensive tracheal expansion driven by tracheal Breathless (Btl) signalling, sustained by glial-derived Branchless (Bnl). We identify glial cells, rather than tumour NBs, as the principal responders to hypoxia, acting through activation of the HIF1α orthologue Sima and downstream Pvr - ERK signalling to promote glial expansion and tumour growth. However, excessive glial Sima signalling, can completely shut down glial proliferation and inhibit tumour growth via increased ROS. These findings reveal an unexpected role for glia in translating oxygen availability into tumour growth signals by integrating tumour-, tracheal- and glial-derived cues within the brain tumour microenvironment.

## Results

### Pros-deficient NB tumours showed increased tracheal expansion

Tumour growth is frequently accompanied by angiogenesis to meet increased oxygen demands (29, 30). As the *Drosophila* tracheal system serves a function analogous to the mammalian vasculature, we investigated whether the tumours caused by the knockdown of Pros induce changes in tracheal morphology. Pros is a key regulator of GMC differentiation (4). In its absence, GMCs fail to differentiate and instead retain stem cell properties, leading to tumour formation. We generated tumours using the QF-UAS system (*elav^C155^-QF2* >*QUAS-pros^Ri^*) (8), where we found that tumour-bearing brains displayed significantly increased tracheal length and branching compared with wild-type (WT) controls (Fig. 1D-G). This poses the possibility that the tumour brain undergoes an adaptive tracheogenic response to increase oxygen supply to meet the energy demands of tumour growth.

### Trachea Btl and glial Bnl support brain tumour growth

We next asked if tracheal branching is required for tumour growth. Tracheal branching in *Drosophila* is controlled by FGF signalling, mediated by the receptor Breathless (Btl) and ligand Branchless (15, 24). To inhibit tracheal branching, we depleted *btl* temporally in tracheal cells (*btl*-GAL4) of tumour-bearing animals from mid -larval instar 1, bypassing embryonic stages of development. This manipulation significantly reduced tracheal branching (Fig. 1H-J) and was accompanied by a marked reduction in tumour size, as measured by Dpn^+^ NB volume (Fig. 1H`, I`, K). In contrast, although tracheal-specific temporal knockdown of *btl* reduced tracheal branching in WT animals (Fig. S1A-C), it had no significant effect on brain volume (Fig. S1A`, B`, D). These findings suggest that NB tumours exhibit an increased dependence on tracheal-derived support compared with their WT counterpart.

Branchless (Bnl) encodes a homolog of mammalian FGF ligand. To identify the cellular source of Bnl in the brain, we examined Bnl expression using the *bnl-lacZ* reporter (31). In superficial sections, *bnl-lacZ* was predominantly expressed in Repo-positive glial cells in both WT and tumour-bearing brains (Fig. 1L-M). In deep sections of tumour brains, *bnl-lacZ* was additionally detected in a cluster of Dpn-positive tumour cells (Fig. S1F) a pattern not observed in WT NBs (Fig. S1E). As glial cells are the main cell type that expressed Bnl, we next knocked down *bnl* using *repo*-GAL4 from late L1 in tumour-bearing animals (Fig. 1N-O). Glial *bnl* knockdown significantly reduced tracheal branching (Fig. 1P) and tumour size (Fig. 1Q), demonstrating that glial-derived Bnl contributes to both tumour-associated tracheal expansion and tumour growth. In contrast, although temporal knockdown of glial *bnl* was effective in reducing tracheal branching in WT brains (Fig. S2A-C), it did not significantly affect brain volume (Fig. S2 A`, B`, D). These findings identify glia cells as the principal source of Bnl in the brain and tracheal remodelling as a key growth-permitting input for Pros tumours.

We next asked whether increasing glial Bnl expression would promote tumour growth (Fig. S2 E-F). Surprisingly, glial overexpression of *bnl* did not enhance tumour growth. Instead, it disrupted tracheal architecture, resulting in excessive terminal tracheal branches compared with controls and was accompanied by severe defects in brain morphology where the ventral nerve cord became elongated (Fig. S2 E-F). These findings indicate that while glial-derived Bnl is required for tumour growth, its precise regulation is essential for maintaining tracheal homeostasis and normal CNS development.

### Glial HIF1α /Sima is activated in tumour brains and promotes glial expansion and tumour growth

Altered terminal trachea branching in *Drosophila* is predominantly driven by low oxygen availability (hypoxia) (25, 31–33). The key regulator of the hypoxia response is HIF1α or Sima in *Drosophila* (34, 35) (Fig. 2A). In normal oxygen state (normoxia), HIF1α is hydroxylated by HIF prolyl hydroxylase (Hph, or PHD in mammals) at specific proline residues within the oxygen-dependent degradation domain (ODD) (36, 37). This allows its recognition by the von Hippel-Lindau (VHL) protein and posterior ubiquitylation and proteasomal degradation. However, under hypoxia, Hph/PHD activity is reduced, preventing the hydroxylation and ubiquitylation of HIF1α (38), leading to its nuclear translocation, and accumulation to activate target gene transcription (37). To determine whether tumour brains exhibit increased hypoxia signalling, we used the HIF-1α activity reporter, Synthetic Hypoxia Response Element nuclear sensor (SyHREns) (39). In superficial and deep sections of WT brains, SyHREns was predominantly expressed in Repo^+^ glial cells (Fig. 2B, arrows); and we observed an upregulation of glial HRE intensity in tumour brains (Fig. 2 B, C, arrows, D). In addition, we found rare Dpn^+^ cells in surface sections of WT brains, but not in tumour brains (Fig. 2 E-F). Furthermore, we found that tracheal cells in tumour brains also displayed a significant increase in HRE intensity compared to that of the WT (Fig. S3G-I). These findings indicate that HIF-1α-dependent hypoxia response is selectively elevated in tumour-associated glia and trachea cells, rather than the tumour itself. Given HIF-1α /Sima activity is highly elevated in the glial cells, we next inhibited Sima in glial cells of tumour brains to assess its role in regulating tumour growth. Glial-specific Sima knockdown resulted in reduced tumour size and glial number (Fig. 2 G-J), and reduced tumour proliferation rate as indicated by S-phase marker EdU (Fig. 2 K), suggesting that glial Sima-dependent hypoxia signalling is required to promote tumour growth. Next, we assessed whether glial Sima is required for tracheal elaboration; we found a significant decrease in total tracheal length (Fig. 2 L), suggesting a role for glial Sima in promoting tracheal expansion. While *sima* knockdown resulted in tumour size reduction, similar manipulations in the WT animals did not affect the size of the WT brain lobe volume (Fig. S4 A-C). Together, our data show that Sima is required in the tumour glial cells to promote tumour growth and tracheal expansion.

**Fig. 2.**
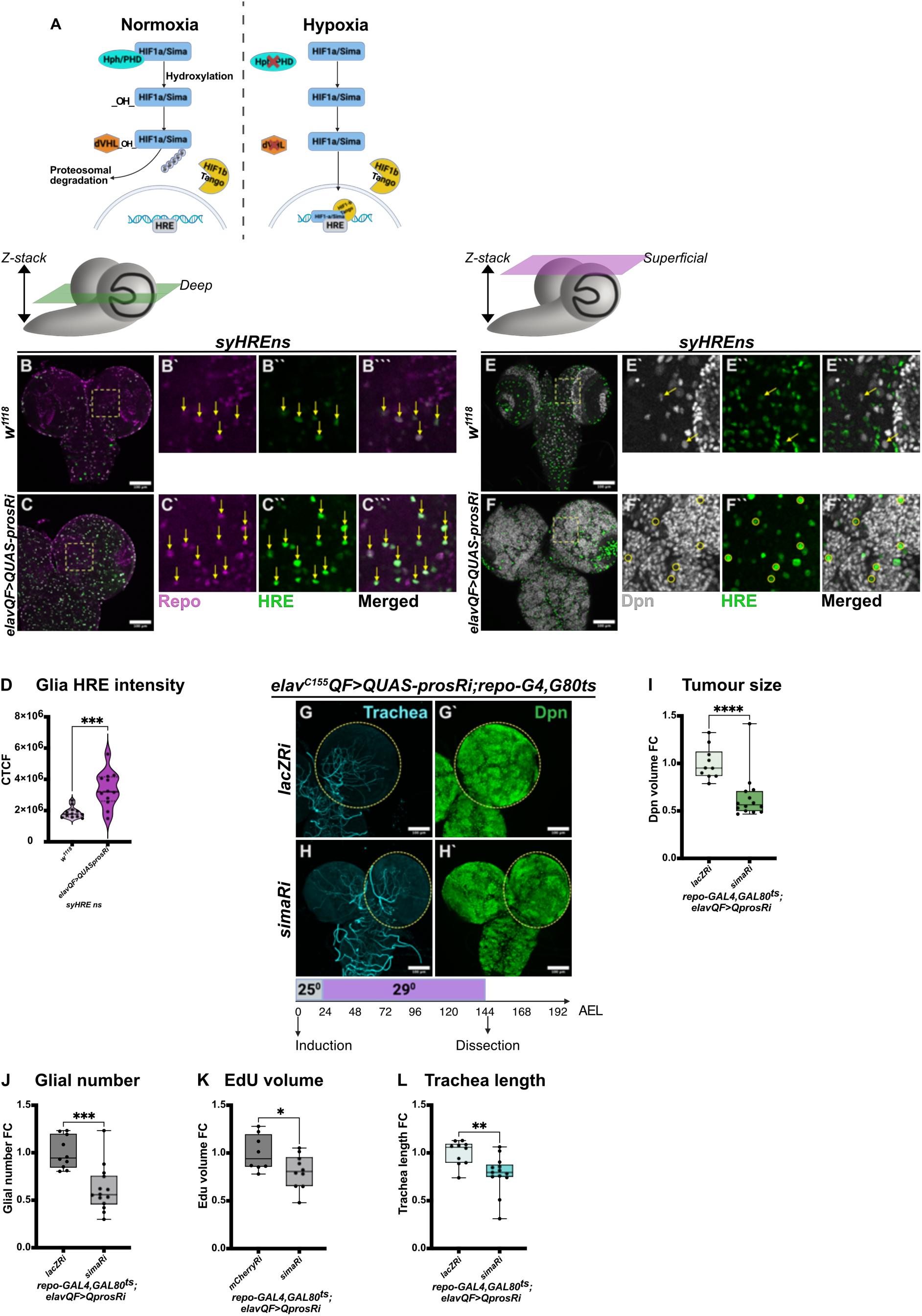
Glial Hif1α/Sima is activated in tumour brains and promotes glial expansion and tumour growth. **(A)** Schematic representation of the hypoxia signalling pathway in *Drosophila*. **(B-C)** Representative single deep section of *w^1118^* brain lobe and *elav^C155^QF>QUAS-pros^Ri^* expressing hypoxia activity reporter *syHREns* (green) and stained for the glial marker Repo (magenta). Scale bar = 100μm. **(B’-B’’’, C’-C’’’)** Zoomed-in images of the boxed areas in B–C. Arrows indicate HRE^+^ Repo^+^ cells. (D) Quantification of HRE intensity of Repo^+^ glial cells in *w^1118^* (n=12, 3 brains) and *elav^C155^QF>QUAS-pros^Ri^* brains (n=12, 3 brains). Mann-Whitney test, (***) p<0.001. **(E-F)** Representative single section of *w^1118^* brain lobe and *elav^C155^QF>QUAS-pros^Ri^* expressing hypoxia activity reporter *syHREns* (green) and stained for the NB marker Dpn (grey). Scale bar = 100μm. **(D’-D’’’, E’-E’’’)** Zoomed-in images of the boxed areas in D and E. Yellow arrows indicate HRE^+^ Dpn^+^ cells, and yellow circles indicate HRE^+^ Dpn^-^ cells. Scale bar = 20 μm. **(G–H’)** Representative maximum-projection images of *elav^C155^QF>QUAS-pros^Ri^* with *repo-GAL4* expression of *lacZ^Ri^* (G and G’) or *sima^Ri^* (H and H’) showing trachea (cyan) and Dpn (green). Scale bar = 100 μm. **(I)** Quantification of Dpn volume (tumour size) in *elav^C155^QF>QUAS-pros^Ri^* with *repo-GAL4* expression of *sima^Ri^* (normalised to *lacZ^Ri^*) (n = 11, 12). Welch’s t-test, (****) p < 0.0001. **(J)** Quantification of glial number in *elav^C155^QF>QUAS-pros^Ri^* with *repo-GAL4* expression of *sima^Ri^* (normalised to *lacZ^Ri^*) (n = 11, 12). Welch’s t-test, (***) p < 0.0001. **(K)** Quantification of EdU volume in *elav^C155^QF>QUAS-pros^Ri^* with *repo-GAL4* expression of *sima^Ri^* (normalised to *mCherry^Ri^*) (n = 8, 10). Welch’s t-test, (*) p < 0.05. **(L)** Quantification of total tracheal length in *sima^Ri^* (normalised to *mCherry^Ri^*) (n = 11, 12). Welch’s t-test, (**) p < 0.01.

### HIF-1α/Sima engages Pvr signalling to promote Pros-deficient tumour growth

To identify direct targets of Sima in the glial cells of tumour brains, we used NanoDam-based Targeted DamID with a BAC-recombineered Sima-GFP line, to profile genome-wide binding of Sima occupancy in L3 cortex glial cells (40, 41). Comparison of WT and tumour brains revealed a distinct set of Sima-bound loci in tumour-bearing animals (Fig. 3A, B). Among the most tumour-enriched Sima targets was *Pvr*, the *Drosophila* homolog of the PDGF/VEGF receptor (Fig. 3A, B, FDR p = 2.88e^-7^). The mitogen-activated protein kinase (MAPK) pathway is a key regulator of oncogenesis and tumour progression (42–44), and has been implicated downstream of Pvf1-Pvr signalling (45). Because Pvr is difficult to detect via immunostaining, we used phosphorylated extracellular signal-regulated kinase (pERK) as a readout of MAPK pathway activation (45). Compared with WT brains, tumour brains exhibited significantly elevated pERK levels in NBs but not glial cells (Fig. 3C–F), while the proportion of glial cells that expressed pERK was elevated (Fig. 3C, D, G). To assess whether HIF-1α/Sima signalling impinges on MAPK signalling, we examined pERK levels in glial cells where *sima* was knocked down via RNAi. We found that glial-specific Sima inhibition caused a significant reduction in pERK intensity (Fig. 3H-J), as well as a reduction in the percentage of glial cells that expressed pERK (Fig. 3H-K).

**Fig. 3.**
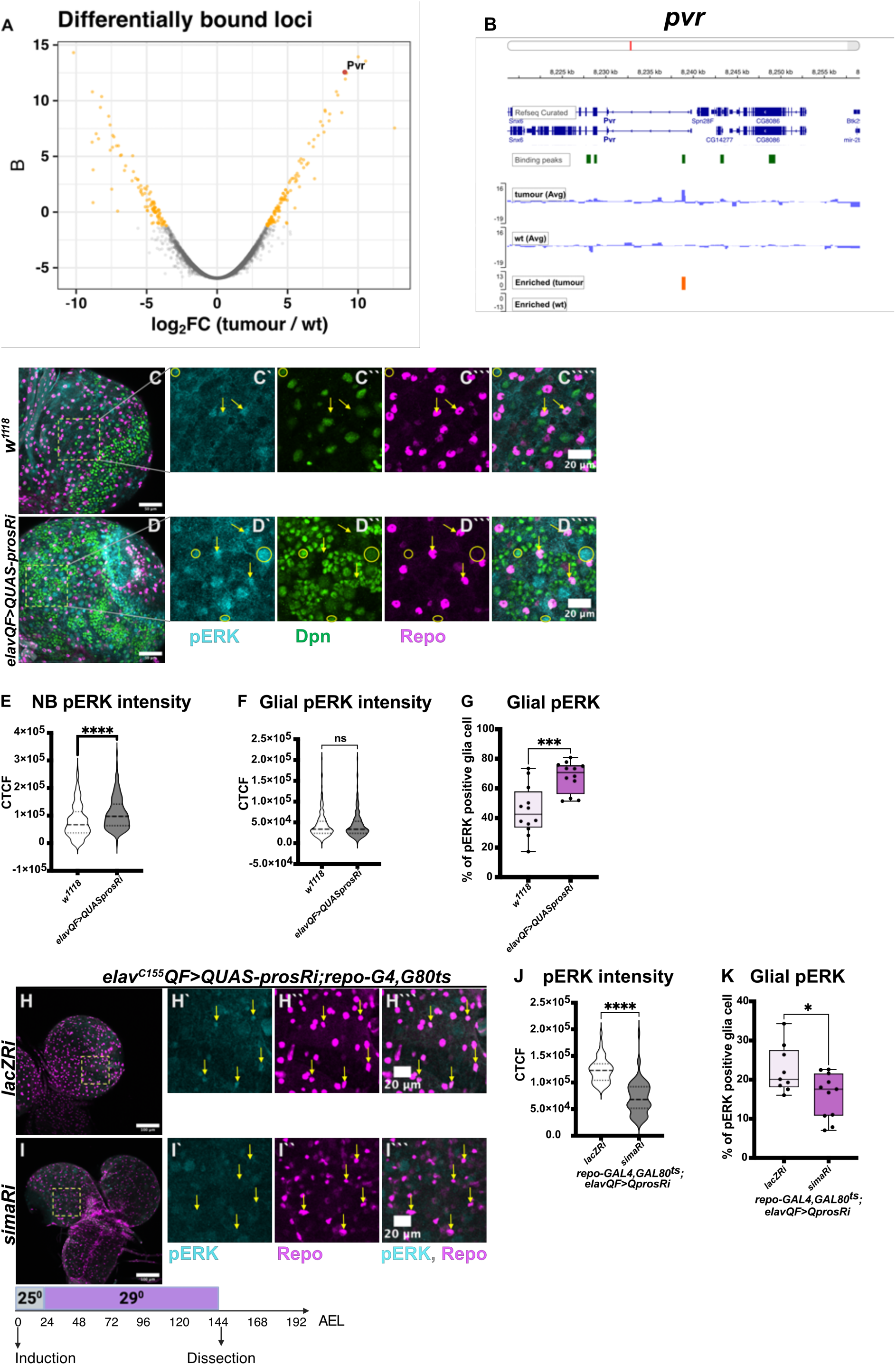
HIF-1α/Sima engages Pvr signalling to promote Pros-deficient tumour growth. **(A)** Volcano plot showing differentially bound loci by Sima between wildtype (wt) *w^1118^* and *elav^C155^QF>QUAS-pros^Ri^* tumour brains. **(B)** Sima-GFP NanoDam binding profile (log2(Dam-fusion/Dam)) at the *pvr* locus in wt and tumour brains. Adjusted p-value = 2.88 x 10^-7^ **(C–D)** Representative maximum-projection images of *w^1118^* and *elav^C155^QF>QUAS-pros^Ri^* tumour brains. Scale bar = 50 μm. **(C’–C’’’’, D’–D’’’’)** Zoomed-in images of the boxed areas in C–D, showing phosphorylated ERK (pERK, cyan), Dpn (green) and Repo (magenta). Yellow arrows indicate pERK^+^ Repo^+^ cells, and yellow circles indicate pERK^+^ Dpn^+^ cells. Scale bar = 20 μm. **(E)** Quantification of pERK intensity in Dpn-positive cells in *w^1118^* (n = 173, 12 brain lobes), *elav^C155^QF>QUAS-pros^Ri^* (n=192, 12 brain lobes). Mann–Whitney test, (****) p < 0.0001. **(F)** Quantification of pERK intensity in Repo-positive cells in *w^1118^* (n = 192, 12 brain lobes), *elav^C155^QF>QUAS-pros^Ri^* (n=192, 12 brain lobes). Mann–Whitney test, (ns) p > 0.05. **(G)** Percentage of Repo^+^ cells expressing pERK in *w^1118^* (n = 12), and *elav^C155^QF>QUAS-pros^Ri^* (n=12). Mann–Whitney test, (***) p < 0.001. **(H–I)** Representative maximum-projection images of *elav^C155^QF>QUAS-pros^Ri^* tumour brains with *repo-GAL4* expression of *lacZ^Ri^* or *sima^Ri^*. Scale bar = 100 μm. **(H’-H’’’ and I’ - I’’’)** Zoomed-in images of the boxed areas in H–I, showing pERK (H’ and I’, cyan), Repo (H’’ and I’’, magenta) and merged images (H’’’ and I’’’). Arrows indicate reduced pERK intensity in I′ compared with H′. Scale bar = 20 μm. **(K)** Quantification of pERK intensity in Repo^+^ cells of *elav^C155^QF>QUAS-pros^Ri^* tumour brains with *repo-GAL4* expression of *lacZ^Ri^* (n = 50, 10 brain lobes) or *sima^Ri^* (n=70, 14 brain lobes) in H and I. Mann–Whitney test, (****) p < 0.0001. **(L)** Percentage of Repo^+^ glial cells expressing pERK in H, I (n = 9, 11). Mann–Whitney test, (*) p < 0.05.

Pvr is a receptor tyrosine kinase that has previously been shown to be expressed in glial cells, while its ligand, PDGF- and VEGF-related factor 1(Pvf1), is produced by larval NBs (46). To determine whether Pvf1-Pvr signalling contributes to tumour growth, we temporally expressed a dominant-negative form of Pvr (*Pvr^DN^*) in glial cells (Fig. 4A, B). Glial-specific expression of *Pvr^DN^* significantly reduced both tumour size and glial number (Fig. 4 A-D), and was accompanied by reduced tumour proliferation, as measured by EdU incorporation (Fig. 4E). The same temporal manipulation did not alter brain volume of WT animals (Fig. S3 D-F), indicating that glial Pvr signalling is specifically required in tumour brains to promote glial expansion and tumour growth. To assess how Pvr signalling is maintained in the glial cells, we knocked down its ligand Pvf1 in tumour NBs using a previously validated RNAi line (26). This manipulation phenocopied glial Pvr inhibition, resulting in suppressed tumour growth and reduced glial number (Fig. 4 F-I). Furthermore, Pvf1 depletion reduced pERK levels in tumour-associated glia, as well as the proportion of pERK^+^ glial cells (Fig. S3 G-J). In contrast, similar temporal *Pvf1* RNAi in WT NB lineages caused no significant effects on brain volume (Fig. S3 K-L), indicating that tumour growth is particularly dependent on Pvf1 signalling.

**Fig. 4.**
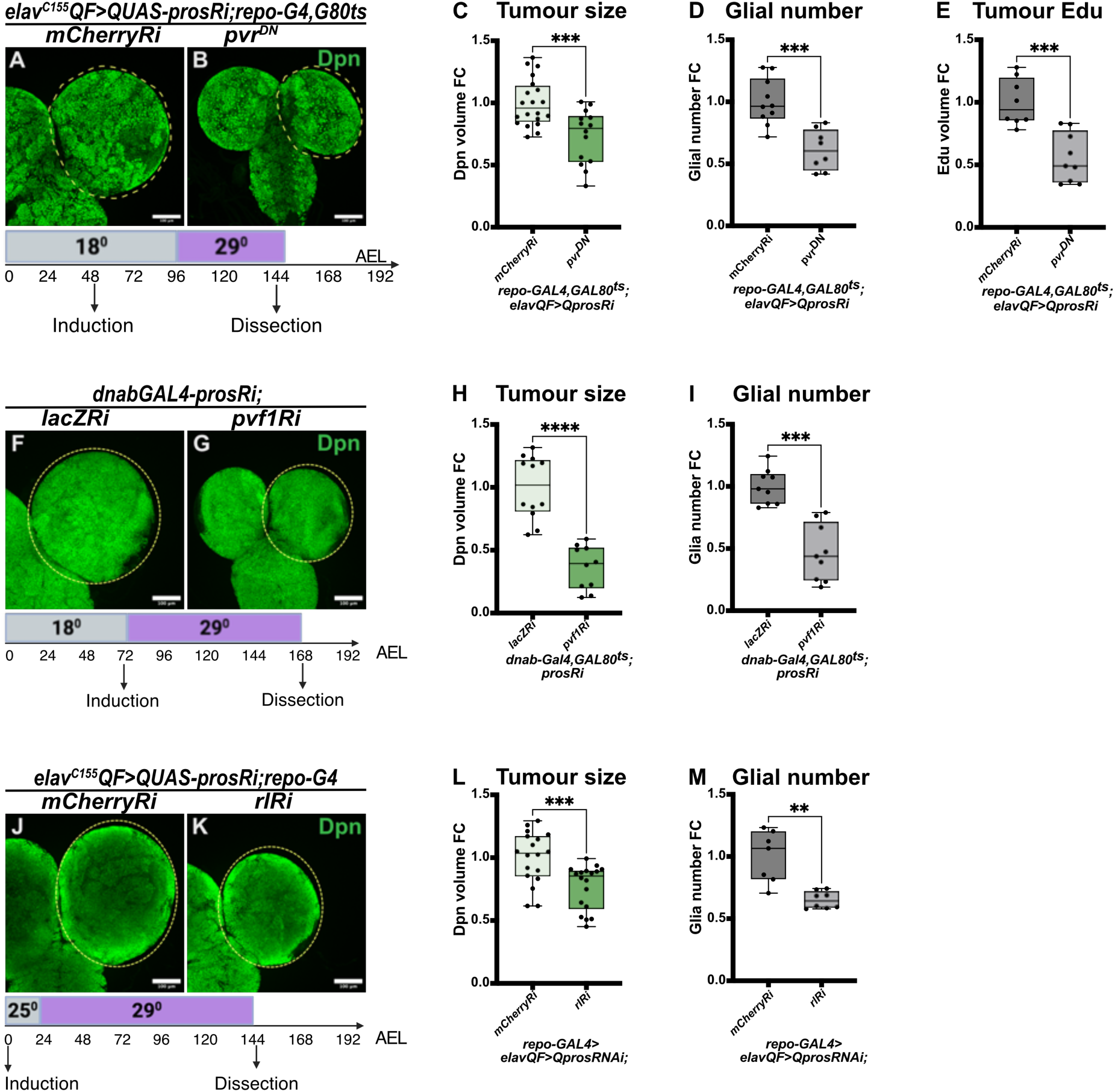
Glial Pvr/ERK and tumour-derived Pvf1 support Pros-deficient tumour growth. (**A-B**) Representative maximum projection images of *elav^C155^QF>QUAS-pros^Ri^* tumour brains with *repo-GAL4* expression of *mCherry^Ri^* or *pvr^DN^*, stained for Dpn (green). Scale bar = 100 μm. (C) Quantification of Dpn volume (tumour size) in *elav^C155^QF>QUAS-pros^Ri^* tumour brains with *repo-GAL4* expression of *pvr^DN^* (normalized to *mCherry^Ri^*) (n= 20, 14). Welch’s t-test (***) p<0.001. **(D)** Quantification of glial number in *elav^C155^QF>QUAS-pros^Ri^* tumour brains with *repo-GAL4* expression of *pvr^DN^* (normalized to *mCherry^Ri^*) (n= 10, 8). Welch’s t-test (***) p<0.001. **(E)** Quantification of EdU volume in *elav^C155^QF>QUAS-pros^Ri^* tumour brains with *repo-GAL4* expression of *pvr^DN^* (normalized to *mCherry^Ri^*) (n= 8, 9). Welch’s t-test (***) p<0.001. (**F-G**). Representative maximum projection images of *dnabGAL4>UAS-pros^Ri^* tumour brain with *dnabGAL4* expression of *lacZ^Ri^* or *pvf1^Ri^* stained for Dpn (green). Scale bar = 100 μm. (**H**) Quantification of Dpn volume (tumour size) in *dnabGAL4>UAS-pros^Ri^* tumour brain with *dnabGAL4* expression of *pvf1^Ri^* (normalized to *lacZ^Ri^*) (n=12,10). Welch’s t-test (****) p<0.0001. (**I**) Quantification of glial number in *dnabGAL4>UAS-pros^Ri^* tumour brain with *dnabGAL4* expression of *pvf1^Ri^* (normalized to *lacZ^Ri^*) (n=9, 9). Welch’s t-test (***) p<0.001. (**J-K**). Representative maximum projection images of *elav^C155^QF>QUAS-pros^Ri^* tumour brains with *repo-GAL4* expression of *mCherry^Ri^* or *rl^Ri^* stained for Dpn (green). Scale bar = 100 μm (**L**) Quantification of Dpn volume (tumour size) in *elav^C155^QF>QUAS-pros^Ri^* tumour brains with *repo-GAL4* expression of *rl^Ri^* (normalized to *mCherry^Ri^*) (n=18,18). Welch’s t-test (***) p<0.001. **(M)** Quantification of glial number in *elav^C155^QF>QUAS-pros^Ri^* tumour brains with *repo-GAL4* expression of *rl^Ri^* (normalized to *mCherry^Ri^*) (n=7, 8). Welch’s t test (**) p<0.005

Trachea-derived Pvf1 has previously been implicated in promoting regenerative responses in the adult midgut (26, 27). We therefore next tested whether tracheal-derived Pvf1 contributes to tumour progression. Trachea-specific knockdown of Pvf1 caused no significant effect on tracheal length or tumour size (Fig. S4 A-D), suggesting that tracheal Pvf1 is dispensable in the context of promoting brain tumour growth. Conversely, tracheal overexpression of Pvf1 was sufficient to increase tracheal length (Fig. S4 E-G), although not sufficient to significantly increase tumour size (Fig. S4 E-H). Together, these findings indicate that Pvf1-Pvr signalling involving the tumour and its surrounding glial cells, but not tracheal cells, alters tumour growth.

To determine whether downstream ERK activity is required for tumour growth, we depleted *rolled*, which encodes *Drosophila* ERK, in glial cells using a previously validated RNAi line (47). Glial-specific *rolled* inhibition significantly reduced both tumour size and glial number (Fig. 4 J-M), while similar manipulations did not alter WT brain volume (Fig. S4 I-K). Together, our findings identify a tumour-induced HIF-1α/Sima-Pvf1-Pvr-ERK signalling axis is required to maintain ERK activity in glial. Together with the requirement for glial Pvr and tumour-derived Pvf1, these findings are consistent with a model in which hypoxia signalling in glia potentiates a Pvr-ERK module that expands the supportive niche and sustains tumour growth.

### Hypoxia and excessive HIF-1α/Sima inhibits tumour growth

Given the elevated HRE response observed in tumour-associated glia, we next tested whether limiting oxygen availability would cause increased hypoxic stress and thereby perturb tumour growth. To test this, we exposed tumour-bearing larvae to hypoxia (2.5% O_2_) for 22 h after critical weight (48) and compared tumour size in hypoxia vs. normoxia (20% O_2_) conditions. Because hypoxia has been reported to reduce larval food intake (49), which itself can suppress Pros tumour growth (8), we also compared the effects of hypoxia v.s. starvation (1% agarose in PBS) on tumour size. We found that exposure to hypoxia significantly reduced tumour size relative to normoxia or starvation (Fig. 5A-D), suggesting that oxygen depletion reduces tumour growth beyond its effects on nutrient supply.

**Fig. 5.**
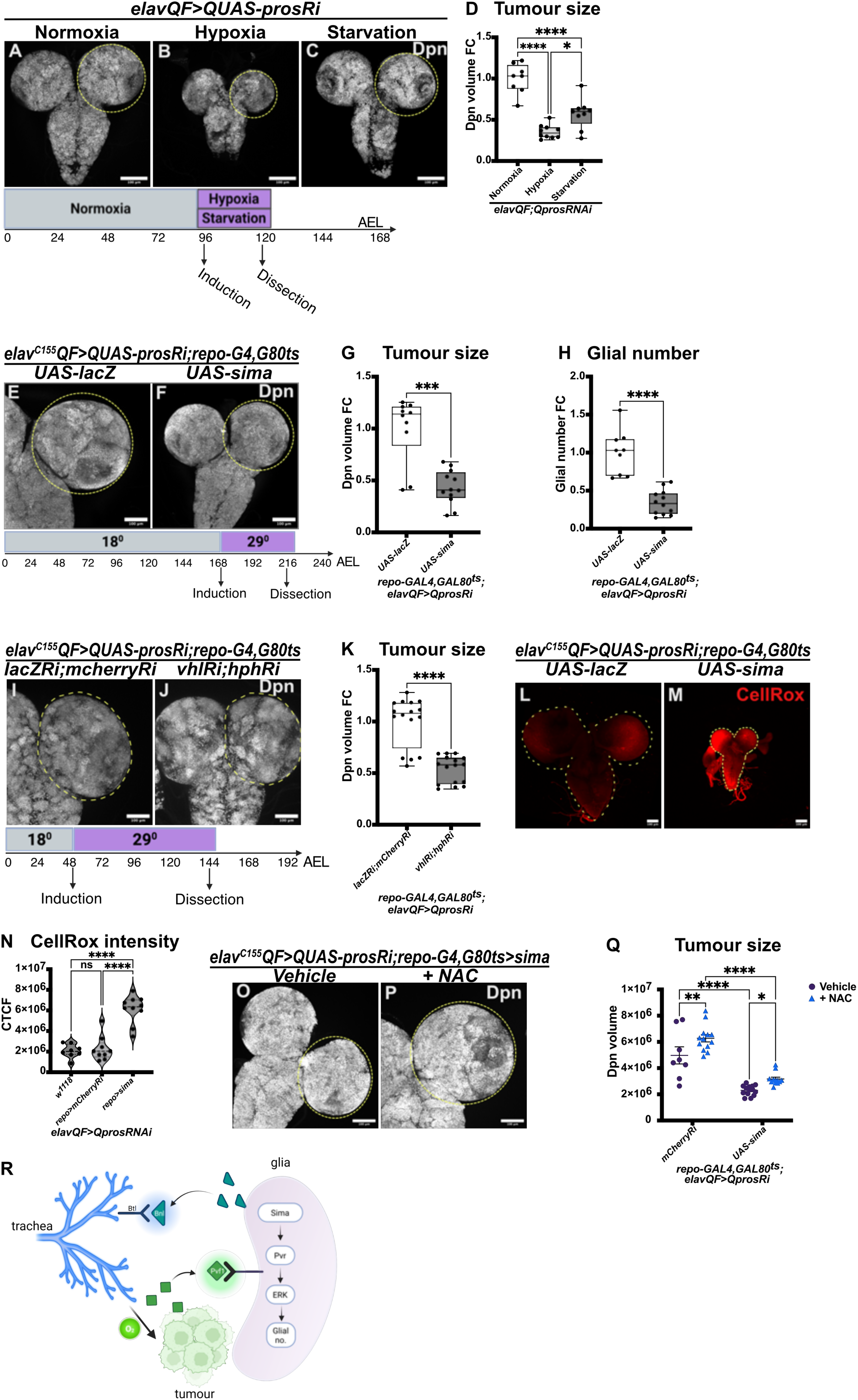
Hypoxia and excessive HIF-1α/Sima inhibits tumour growth. **(A–C)** Representative maximum-projection images of *elav^C155^QF>QUAS-pros^Ri^* tumour brains subjected to normoxia, hypoxia or starvation, stained for Dpn (grey). Scale bar = 100 μm. **(D)** Quantification of Dpn volume (tumour size) under hypoxia or starvation (normalised to normoxia) (n = 8, 10, 9). Ordinary one-way ANOVA followed by Tukey’s multiple-comparisons test, (\**) p < 0.05, (*\*\*\*\*) p < 0.0001. **(E-F)** Representative maximum-projection images of *elav^C155^QF>QUAS-pros^Ri^* tumour brains with *repo-GAL4* expression of *UAS-lacZ* or *UAS-sima*, stained for Dpn (grey). Scale bar = 100 μm. **(G)** Quantification of Dpn volume (tumour size) in *elav^C155^QF>QUAS-pros^Ri^* tumour brains with *repo-GAL4*, expression of *UAS-sima* (normalised to *UAS-lacZ*) (n = 10, 12). Mann–Whitney test, (***) p < 0.001. **(H)** Quantification of glial number in *elav^C155^QF>QUAS-pros^Ri^* tumour brains with *repo-GAL4*, expression of *UAS-sima* (normalised to *UAS*-*lacZ*) (n = 9, 12). Welch’s t-test, (****) p < 0.0001. **(I-J)** Representative maximum-projection images of *elav^C155^QF>QUAS-pros^Ri^* tumour brains with *repo-GAL4* expression of *lacZ^Ri^*;*mCherry^Ri^* or *vhl^Ri^;hph^Ri^*, stained for Dpn (grey). Scale bar = 100 μm. **(K**) Quantification of Dpn volume (tumour size) in *elav^C155^QF>QUAS-pros^Ri^* tumour brains with *repo-GAL4* expression of *vhl^Ri^;hph^Ri^* (normalised to *lacZ^Ri^;mCherry^Ri^*) (n = 16, 16). Mann–Whitney test, (****) p < 0.0001. **(L-M)** Representative maximum-projection images of w*^1118^* and *elav^C155^QF>QUAS-pros^Ri^* tumour brains with *repo-GAL4* expression of *UAS*-*lacZ* or *UAS*-*sima*, stained for CellROX (red). Scale bar = 100 μm. **(N**) Quantification of CellRox intensity in w*^1118^*, *elav^C155^QF>QUAS-pros^Ri^;repo>lacZ* and or *elav^C155^QF>QUAS-pros^Ri^;repo>sima* tumour brains. (n = 8, 9, 10). Ordinary one-way ANOVA followed by Tukey’s multiple-comparisons test, (ns*) p > 0.05, (*\*\*\*\*) p < 0.0001. **(O-P)** Representative maximum-projection images of *elav^C155^QF>QUAS-pros^Ri^* tumour brains with *repo-GAL4* expression of *UAS*-*sima*, fed food with vehicle or N-acetylcysteine (vehicle, +NAC respectively), and stained for Dpn (grey). Scale bar = 100 μm. **(Q)** Quantification of Dpn volume (tumour size) in *elav^C155^QF>QUAS-pros^Ri^* tumour brains with *repo-GAL4* expression of *UAS-mCherry^Ri^* or *UAS-sima*, fed food with vehicle or N-acetylcysteine (normalised to vehicle) (n = 8, 14, 13, 12). Mann–Whitney test, (*) p < 0.05, (**) p < 0.01 (****) p < 0.0001. **(R)** Model: In tumour-bearing brains, tracheal expansion is associated with hypoxia and depends on tracheal Btl signalling supported by glia-derived Bnl. Despite tracheal remodelling, HIF1α/Sima activity is increased in glia, where Sima/Pvr/ERK signalling alters glial number and supports tumour growth. Pvr/ERK signalling in glia is dependent on tumour-derived Pvf1.

To specifically increase hypoxia signalling in the glial cells of tumour brains, we overexpressed Sima in glia cells from early L3 (matching the age / developmental timepoints of animals in environmental hypoxia/starvation treatment). Strikingly, this manipulation caused a dramatic reduction in tumour size and glial number (Fig. 5 E-H). Similar results were obtained using cortex glial drivers: *wrapper-GAL4* and *NP2222-GAL4* (Fig. S5 A-C, and D-F). To determine the basis of this growth suppression, we examined tumour cell death and proliferation. While Sima overexpression had no detectable effect on cell death (Fig. S5 G), it caused a cessation of tumour proliferation, as measured by EdU incorporation (Fig. S5 H). Similarly, temporal glial-specific inhibition of negative regulators of Sima, HIF prolyl hydroxylase (*hph*) and *von Hippel-Lindau* (*vhl*) in tumour brains, also resulted in significant reductions in tumour size (Fig. 5 I-K). Importantly, the effects of these temporal manipulations were specific to the tumour, as pan-glial or cortex glial-specific Sima overexpression and pan-glial knockdown of *hph* or *vhl* did not significantly alter brain volume in WT animals (Fig. S5 I-N).

In the *Drosophila* intestine, elevated reactive oxygen species (ROS) has been shown to promote terminal tracheal branching (28, 50). Moreover, disruption of ND75, a core subunit of mitochondrial electron transport chain Complex I, increased ROS and inhibited Pros tumour growth (51). We therefore asked whether increased ROS could contribute to tumour inhibition induced by glial Sima activation. Using the CellROX probe, we found that while tumour brains did not display enhanced ROS compared to the WT control; glial-specific Sima overexpression caused a significant increase in ROS levels in tumour brains (Fig. 5 L-N). Consistent with this, dietary supplementation with the antioxidant N-acetyl cysteine (NAC) partially rescued tumour size upon Sima overexpression (Fig. 5 O-Q), suggesting that ROS is a key contributor to brain tumour growth. Together, these findings suggest that excessive activation of the glial hypoxia response drives ROS accumulation to reduce tumour growth.

## Discussion

Sustained tumour growth requires continuous access to oxygen and nutrients, making interactions between tumour cells and their surrounding microenvironment a critical determinant of tumour progression (52, 53). We demonstrate (Fig. 5R) that *Pros*-deficient tumours remodel the CNS tracheal network via a glial Branchless - tracheal Breathless signalling axis, however, the glial niche surrounding tumour lineages remain hypoxic. This hypoxic glia niche, is the main responder of reduced oxygen, activating the HIF1α orthologue Sima to drive tracheal expansion and a Pvr - ERK signalling module that increases glial number and sustains tumour growth. Moreover, we show that tumour growth depends on a finely balanced hypoxia response: while endogenous glial Sima activity promotes niche expansion and tumour progression, further elevation of glial hypoxia signalling leads to ROS accumulation and arrests tumour proliferation. Together, these findings identify glia as a hypoxia-responsive niche that couples oxygen sensing to structural remodelling and growth control within the brain tumour microenvironment.

The structural plasticity of the trachea is crucial for the animal’s response to oxygen stress (25, 32) or regenerative response (50). Previously, studies in the gut and wing disc tumour models have identified that tumour-induced HIF1α /Sima could initiate FGF signalling, which promotes tracheation of the tumour, to increase oxygenation essential for tumour growth (28, 54). Additionally, metastatic tumour cells were previously shown to be associated with the expansion of the trachea network (55). Here, in the context of NB tumours caused by Pros knockdown, despite the compensatory increase in trachea branching, we found that the tumour glial cells exhibited increased hypoxia. Using the HRE sensor, we found that in contrast with a previous report (56), glial cells exhibited the highest levels of hypoxia activity, whereas NBs, which were previously implicated to be the most hypoxic cell type, exhibited little HIF1α /Sima activity. The observation that tumour-associated glia, rather than NBs, exhibit the strongest hypoxia response suggests that oxygen sensing may be compartmentalised within the tumour microenvironment. Glial cells may function as specialised environmental sensors that detect local oxygen imbalance and coordinate adaptive responses in surrounding tissues.

Given the already hypoxic status of the glial cells, further hypoxia, caused by glial-specific upregulation of HIF1α /Sima, caused increased ROS, which in turn reduced tumour size. As ROS and HIF1α /Sima can reciprocally influence each other (57), this manipulation may cause increased metabolic stress, which could potentially suppress tumour growth. This is reminiscent of previous reports, where the disruption of Mitochondrial complex I, responsible for increased ROS generation (58), can cause drastic reductions in Pros tumour growth (51). Our findings further suggest that tumour growth requires a finely balanced hypoxia response. While endogenous Sima activity supports tumour progression, further elevation of Sima in glia suppresses growth, likely reflecting a shift from adaptive signalling to pathological stress.

Abnormal PDGF and VEGF activities have been reported in a wide range of human tumours, and high expression levels of PDGFRs/PDGFs has been shown to be correlated with invasiveness and enhanced tumour size. In the gut, Yorkie tumours have been shown to express high levels of Pvf1 to promote tumour growth and systemic tissue wasting (45), where a recent study showed that tumour-secreted Pvf1 is essential for the tracheal growth around the tumour (59). During homeostatic tissue growth, it has also been shown that Pvf1 can communicate with distant tissues such as the oenocytes (60). Here, we found that brain tumours are also highly dependent on the glial Pvr and tumour-derived Pvf1. Targeted DamID identifies Pvr as a Sima-bound, tumour-enriched locus in cortex glia, and glial Sima is required to maintain ERK activity in glia. Although our data place Sima upstream of Pvr-dependent ERK activation, further work will be needed to determine whether Sima directly regulates *pvr* transcription, or acts more broadly to modulate the competence of glia to respond to Pvf1. Therefore, our model suggests that HIF1α/Sima, through Pvr and ERK, promotes the expansion in the supportive glial niche, which is required to sustain tumour growth. We find that tumour growth generates a hypoxic glial niche that responds through HIF1α/Sima-dependent signalling. Rather than acting directly on tumour cells, this pathway remodels glial behaviour through Pvr-ERK signalling, thereby regulating the supportive capacity of the niche to regulate tumour growth.

In summary, our work shows that NB tumours in the *Drosophila* CNS co-opt developmental pathways controlling oxygen delivery and niche behaviour to sustain growth. Glial cells emerge as specialised environmental sensors that detect local hypoxia and orchestrate both tracheal remodelling and glial niche expansion via HIF1α/Sima – Bnl - Btl and Sima - Pvr - ERK signalling. The demonstration that tumour growth is constrained when glial hypoxia signalling is driven beyond its adaptive range, in part through ROS, suggests that manipulating niche hypoxia responses may represent a general strategy to limit tumour progression. Given the conservation of HIF, PDGF/VEGF receptor and MAPK signalling in mammalian astrocytes and brain tumours, our findings provide a conceptual framework for understanding how glial cells and vascular structures cooperate to control tumour growth in the vertebrate CNS.

### Materials and methods Fly husbandry and strain

*Drosophila melanogaster* strains were reared on standard food at room temperature, except for *elavQF>QUAS-prosRi* strains, which were reared on standard food with extra yeast sprinkles. The standard food contains 0.42% food-grade agar, 5.25% frozen yeast, 4.38% glucose, and 4.97% polenta. Unless specified, crosses were made at 25°C ; after 24 hours, crosses were then moved to 29°C and dissected at late L3. For temporal knockdown or overexpression using GAL80^ts^, crosses were made at 18°C, transgene induction occurred at 29°C after by-passing embryonic development (>48 hrs AEL at 18°C) or critical weight (168 h ALH at 18°C), and larvae were dissected at late L3.

### Fly strains

*btl-GAL4* (Kyoto DGRC 109128), *elav-QF2^C155^* (BDSC 66466), *dnab-GAL4, UAS-CD8::GFP* (73), *NP2222-GAL4* (Kyoto DGRC 112830), *repo-GAL4* (BDSC 7415), *TaDaM-traNLS-NanoDam* (61) *wrapper-GAL4* (BDSC 45784), *syHREns* (45), *bnl-lacZ* (BDSC 11704), Q*UAS-prosRNAi* (16), *UAS-bnl* (BDSC 64231), *UAS-bnlRNAi* (BDSC 34572), *UAS-btlRNAi* (BDSC 43544), *UAS-hphRNAi* (NIG 1114R-2), *UAS-lacZ,* (BDSC 51670), *UAS-lacZ.nls,* (BDSC 3956), *UAS-lacZRNAi* (GD-51446), *UAS-mCherryRNAi* (BDSC 35785), *UAS-prosRNAi* (BDSC 42538), *UAS-rlRNAi* (VDRC-109108), *UAS-sima* (BDSC 9582), *UAS-simaRNAi* (BDSC 26207), *UAS-vhlRNAi* (VDRC-108920*), UAS-pvr^DN^* (BDSC 58430), *UAS-pvf1* (BDSC 58425), *pvf1RNAi* (BDSC 39038), and *w^1118^*.

### Starvation and hypoxia

For starvation and hypoxia experiments, larvae were first raised in fed and normoxic conditions at 25°C and selected at 48 hours after larval hatching (ALH) within a 3-hour time window and then aged until they attained critical weight (68-72 hrs ALH at 25°C). For starvation, post-CW larvae were transferred to a fresh standard food (fed) or 0.42% agar (starvation), while in hypoxia experiment, post-CW larvae were transferred to fresh standard food and kept in either 20% (normoxia) or 2.5% oxygen (hypoxia) incubators. Both starvation and hypoxia were done for 22 hours.

### NAC feeding

Eggs were laid at 18°C, and animals were allowed to develop on standard food for 7 days, after which they were fed either normal (0mg/ml NAC) or antioxidant (2mg/ml NAC supplemented) food and returned to 18°C for a day. On day 8 AEL, larvae on NAC-supplemented food as well as vehicle control were transferred to 29 degrees for GAL4 induction for 2 days.

### Immunostaining

Fly brains were dissected in PBS, fixed for 20 minutes in 4% formaldehyde (Sigma-Aldrich, #F8775) in PBS and washed in 0.5% PBST (PBS + 0.5% TritonX-100 (Sigma-Aldrich, #T8787)). Brains were incubated with primary and secondary antibodies in 0.5% PBST overnight at 4°C. Samples were mounted in 80% glycerol in PBS for image acquisition. The primary antibodies used were rat anti-Dpn (1:200; Abcam, 195172), mouse anti-Repo (1:50; DSHB, 8D12), rabbit anti-DCP1 (1:100; Cell. signalling, 9578S), chicken anti-β-galactosidase (1:1000; Abcam, 9361), rabbit anti-pERK (1:200; Cell Signalling, 4370). Secondary antibodies conjugated to Alexa 555, 568 488, and Alexa 647 (Molecular Probes) were used at 1:500. Highly cross-adsorbed secondary antibodies were used to minimize cross-reactivity between mouse anti-Repo and rat anti-Dpn. DAPI (Molecular Probes) was used at 1:1000.

### CellROX staining

*Drosophila* larvae were dissected in Schnider’s media and incubated with CellROX Deep Red for 30 min at room temperature. The brains were then fixed for 20 min in 4% formaldehyde and imaged immediately.

### Image acquisition, process and analysis

Images of fixed samples were collected on an Olympus FV3000 confocal microscope, using 2 μm-spaced Z stacks. Trachea was acquired from either the autofluorescence of 405 channel (62, 63) or EGFP channel for *btl-GAL4>UASGFP* line. Images were processed with https://imagej.net/software/fiji/.

### Tumour and brain size measurement

The total volume (voxels) of the tumour (Dpn) or control (DAPI) were measured from the 3D reconstructions of confocal Z-stacks of each sample using Volocity software (Improvision).

### Tracheal measurement

Tracheal length was measured from 3D reconstruction of the acquired z-stack images using Volocity. The “tract” function of Volocity was applied to trace the filaments (trachea) in the image, and the calculated skeletal length reading of the tract/filament was taken. In Figs 1F and G, tracheal length and number of branches were measured from 3D reconstruction of the image using the surface and filament function of Imaris software (Bitpane).

### Glial cell number measurements

Glial numbers were automatically counted from the 3D reconstruction of confocal Z-stacks of each larval brain lobe using a Fiji macro “DeadEasy larval Glia” (64), followed by a FIJI plugin called 3D Objects Counter.

For all measurements using Volocity such tumour or brain size, trachea length, Edu volume and DCP1 volume, the parameter settings were left on auto or adjusted based on image signal intensity.

### Colocalization measurement

CellProfiler software version 4.2.8 was used to measure the number of pERK-expressing neuroblasts (Dpn) or glia (Repo) cells in Fig. 3G and K. Colocalization of pERK with glial was measured from a 2D reconstruction of the two confocal sections. The same setting was used across all samples.

### Edu labelling

EdU in vitro labelling was used to detect dividing cells. Late L3 larval brains were dissected in PBS and incubated in 10 μM EdU/PBS for 20 min before fixation and primary and secondary antibody staining. EdU detection was performed using Click-iT EdU Cell Proliferation Kit (Invitrogen, #C10340), following the manufacturer’s instructions.

### Intensity measurements

Using the oval, polygon, or freehand selection tool in Fiji, regions of interest (ROIs) were manually drawn around individual glial cells or NBs expressing HRE or pERK from a single section of a confocal image. Fluorescence intensity was quantified by calculating the corrected total cell fluorescence (CTCF) using the formula: **CTCF = Integrated Density − (Cell Area × Mean Background Fluorescence)**. Background fluorescence was measured from outside of the sample within the same image. To ensure consistency, equivalent Z sections or image stacks acquired under identical imaging conditions were used for both control and experimental groups.

### Targeted DamID (TaDa)

For TaDa experiments, eggs from mated flies were collected on apple juice plates at 25°C for 4 hours and transferred to 18°C for 48 hours until larval hatching. Newly hatched L1 larvae were transferred to fresh fly food and grown for an additional 5 days (for wildtype) or 7 days (for tumour-bearing, adjusting for their developmental delay in L3) at 18°C until mid-L3. The L3 larvae were then moved to 29°C for 24 hours to allow for GAL4-driven TaDa induction. After 24 hours of induction, larval brains were dissected in PBS for downstream TaDa processing. N=50 (for wildtype) and n= 39 (for tumour) brains were dissected for each genotype, with three biological replicates collected. Genomic DNA was extracted using Monarch Spin gDNA extraction kit (NEB) based on the manufacturer’s protocol, followed by DpnI digestion and ligation-mediated PCR amplification as previously described (65). After sonication to a mean fragment size of 300bp, samples were processed for Illumina Next-generation Sequencing as previously described (65).

### Targeted DamID data analysis

Next-generation sequencing FASTQ data were processed using damidseq_pipeline v1.6.3 (66) using default options. Peaks were called on each binding replicate using find_peaks v1.2 (41) using default options. Differential binding analysis and volcano plots were carried out using the damidBind R package v0.99.14 (67), applying quantile normalisation across datasets, and otherwise using default package options.

### Statistical analysis

All statistical analyses were conducted using GraphPad Prism 11.0 and the analyses have been stated in the Figure legends. For experiments with two genotypes or conditions, two-tailed unpaired Student’s t-tests were used to test for significant differences. The Welch’s correction was applied in cases of unequal variances, and the Mann-Whitney U test was used in the cases of violated normality. In Figures 5D, 5N and 5Q, ordinary one-way ANOVA was used, followed by a Tukey’s multiple comparison test. For all histograms, error bars represent SEM. p and adjusted-p values are reported as follows: p>0.05, ns (not significant); p<0.05, *; p<0.01, **; p<0.001, ***; p<0.0001, ****, p<0.0001.

## Acknowledgements

We thank the Bloomington *Drosophil*a Stock Centre, Vienna *Drosophila* Resource Centre (VDRC), and Developmental Studies Hybridoma Bank (DSHB) for fly stocks and antibodies. We thank OZDros for *Drosophila* quarantine, Centre for Advanced Histology and Microscopy (RRID:SCR_025432) at Peter MacCallum Cancer Centre for access, service and support.

PO is funded by a PhD scholarship from The University of Melbourne. OJM’s laboratory is supported by an NHMRC Ideas Grant (APP2029752). LYC’s laboratory is supported by funding from the NHMRC Ideas Grant (APP2011289).

## Declaration of generative AI and AI-assisted technologies in the manuscript preparation process

During the preparation of this work, the author(s) used Co-pilot for grammatical checks. The author(s) reviewed and edited the output as needed and take full responsibility for the content of the published article.

## References

1. Urbach R, Technau GM. Neuroblast formation and patterning during early brain development in Drosophila. Bioessays. 2004;26(7):739–51.

2. Götz M, Huttner WB. The cell biology of neurogenesis. Nature reviews Molecular cell biology. 2005;6(10):777–88.

3. Nguyen P-K, Cheng LY. Non-autonomous regulation of neurogenesis by extrinsic cues: a Drosophila perspective. Oxford Open Neuroscience. 2022;1:kvac004.

4. Choksi SP, Southall TD, Bossing T, Edoff K, de Wit E, Fischer BE, et al. Prospero acts as a binary switch between self-renewal and differentiation in Drosophila neural stem cells. Developmental cell. 2006;11(6):775–89.

5. Betschinger J, Mechtler K, Knoblich JA. Asymmetric segregation of the tumor suppressor brat regulates self-renewal in Drosophila neural stem cells. Cell. 2006;124(6):1241–53.

6. Speder P, Brand AH. Systemic and local cues drive neural stem cell niche remodelling during neurogenesis in Drosophila. elife. 2018;7:e30413.

7. Dong Q, Zavortink M, Froldi F, Golenkina S, Lam T, Cheng LY. Glial Hedgehog signalling and lipid metabolism regulate neural stem cell proliferation in Drosophila. The EMBO Reports. 2021;22(5):EMBR202052130.

8. Dong Q, Alvarez-Ochoa E, Nguyen P-K, Orih P, Fahey-Lozano N, Kosakamoto H, et al. The blood–brain barrier regulates brain tumor growth through the SLC36 amino acid transporter Pathetic in Drosophila. PLoS Biology. 2025;23(11):e3003496.

9. Rujano MA, Briand D, Ðelić B, Marc J, Spéder P. An interplay between cellular growth and atypical fusion defines morphogenesis of a modular glial niche in Drosophila. Nature communications. 2022;13(1):4999.

10. Sousa-Nunes R, Yee LL, Gould AP. Fat cells reactivate quiescent neuroblasts via TOR and glial insulin relays in Drosophila. Nature. 2011;471(7339):508–12.

11. Yuan X, Sipe CW, Suzawa M, Bland ML, Siegrist SE. Dilp-2–mediated PI3-kinase activation coordinates reactivation of quiescent neuroblasts with growth of their glial stem cell niche. PLoS Biology. 2020;18(5):e3000721.

12. Chell JM, Brand AH. Nutrition-responsive glia control exit of neural stem cells from quiescence. Cell. 2010;143(7):1161–73.

13. Gualtieri M, Jabre S, Mornico D, Hamon M, Letort G, Maurange C, et al. Cell competition overcomes host tissue resistance to unleash tumor growth in a Drosophila brain cancer model. Proceedings of the National Academy of Sciences. 2026;123(28):e2523832123.

14. Cristina AS, Letort G, Perthame E, Rigaud S, Briand D, Kukde A, et al. Adhesion-controlled mechanics of the glial niche regulate neural stem cell proliferative potential. Developmental Cell. 2026;61(6):1254–72. e11.

15. Hayashi S, Kondo T. Development and function of the Drosophila tracheal system. Genetics. 2018;209(2):367–80.

16. Hartenstein V, Spindler S, Pereanu W, Fung S. The development of the Drosophila larval brain. Brain development in Drosophila melanogaster. 2008:1–31.

17. Peterson SJ, Krasnow MA. Subcellular trafficking of FGF controls tracheal invasion of Drosophila flight muscle. Cell. 2015;160(1):313–23.

18. Baccino-Calace M, Prieto D, Cantera R, Egger B. Compartment and cell-type specific hypoxia responses in the developing Drosophila brain. Biology open. 2020;9(8):bio053629.

19. Chen F, Zhuang X, Lin L, Yu P, Wang Y, Shi Y, et al. New horizons in tumor microenvironment biology: challenges and opportunities. BMC medicine. 2015;13(1):45.

20. Abadjian M-CZ, Edwards WB, Anderson CJ. Imaging the tumor microenvironment. Tumor immune microenvironment in cancer progression and cancer therapy. 2017:229–57.

21. Muz B, De La Puente P, Azab F, Kareem Azab A. The role of hypoxia in cancer progression, angiogenesis, metastasis, and resistance to therapy. Hypoxia. 2015:83–92.

22. Junttila MR, De Sauvage FJ. Influence of tumour micro-environment heterogeneity on therapeutic response. Nature. 2013;501(7467):346–54.

23. Kotini MP, Mäe MA, Belting H-G, Betsholtz C, Affolter M. Sprouting and anastomosis in the Drosophila trachea and the vertebrate vasculature: Similarities and differences in cell behaviour. Vascular pharmacology. 2019;112:8–16.

24. Ghabrial A, Luschnig S, Metzstein MM, Krasnow MA. Branching morphogenesis of the Drosophila tracheal system. Annual review of cell and developmental biology. 2003;19(1):623–47.

25. Linneweber GA, Jacobson J, Busch KE, Hudry B, Christov CP, Dormann D, et al. Neuronal control of metabolism through nutrient-dependent modulation of tracheal branching. Cell. 2014;156(1):69–83.

26. Medina AB, Perochon J, Tian Y, Johnson CT, Holcombe J, Ramesh P, et al. Neuroendocrine control of intestinal regeneration through the vascular niche in Drosophila. Developmental Cell. 2025;60(22):3085–101. e6.

27. Mackay D, John A, Christensen C, Connolly E, Loudhaief R, Tanari A, et al. Pvf1-Pvr-mediated crosstalk between trachea and gut guides intestinal stem cell migration to promote gut regeneration. Nature Communications. 2025;16(1):8597.

28. Tamamouna V, Rahman MM, Petersson M, Charalambous I, Kux K, Mainor H, et al. Remodelling of oxygen-transporting tracheoles drives intestinal regeneration and tumorigenesis in Drosophila. Nature cell biology. 2021;23(5):497–510.

29. Reid MA, Kong M. Dealing with hunger: Metabolic stress responses in tumors. Journal of carcinogenesis. 2013;12:17.

30. Cognet G, Muir A. Identifying metabolic limitations in the tumor microenvironment. Science Advances. 2024;10(40):eadq7305.

31. Centanin L, Dekanty A, Romero N, Irisarri M, Gorr TA, Wappner P. Cell autonomy of HIF effects in Drosophila: tracheal cells sense hypoxia and induce terminal branch sprouting. Developmental cell. 2008;14(4):547–58.

32. Jarecki J, Johnson E, Krasnow MA. Oxygen regulation of airway branching in Drosophila is mediated by branchless FGF. Cell. 1999;99(2):211–20.

33. Centanin L, Gorr TA, Wappner P. Tracheal remodelling in response to hypoxia. Journal of insect physiology. 2010;56(5):447–54.

34. Bacon NC, Wappner P, O’Rourke JF, Bartlett SM, Shilo B, Pugh CW, et al. Regulation of theDrosophilabHLH-PAS Protein Sima by Hypoxia: Functional Evidence for Homology with Mammalian HIF-1α. Biochemical and biophysical research communications. 1998;249(3):811–6.

35. Wang GL, Semenza GL. General involvement of hypoxia-inducible factor 1 in transcriptional response to hypoxia. Proceedings of the National Academy of Sciences. 1993;90(9):4304–8.

36. Huang LE, Gu J, Schau M, Bunn HF. Regulation of hypoxia-inducible factor 1α is mediated by an O2-dependent degradation domain via the ubiquitin-proteasome pathway. Proceedings of the National Academy of Sciences. 1998;95(14):7987–92.

37. Irisarri M, Lavista-Llanos S, Romero NM, Centanin L, Dekanty A, Wappner P. Central role of the oxygen-dependent degradation domain of Drosophila HIFα/Sima in oxygen-dependent nuclear export. Molecular biology of the cell. 2009;20(17):3878–87.

38. Ivan M, Kondo K, Yang H, Kim W, Valiando J, Ohh M, et al. HIFα targeted for VHL-mediated destruction by proline hydroxylation: implications for O2 sensing. Science. 2001;292(5516):464–8.

39. Zhao Y, Alexandre C, Kelly G, Vincent J-P, Perez-Mockus G. HIF-1α-mediated feedback prevents TOR signalling from depleting oxygen supply and triggering stress during normal development. Nature Communications. 2025.

40. Southall TD, Gold KS, Egger B, Davidson CM, Caygill EE, Marshall OJ, et al. Cell-type-specific profiling of gene expression and chromatin binding without cell isolation: assaying RNA Pol II occupancy in neural stem cells. Developmental cell. 2013;26(1):101–12.

41. Marshall OJ, Southall TD, Cheetham SW, Brand AH. Cell-type-specific profiling of protein–DNA interactions without cell isolation using targeted DamID with next-generation sequencing. Nature protocols. 2016;11(9):1586–98.

42. Braicu C, Buse M, Busuioc C, Drula R, Gulei D, Raduly L, et al. A comprehensive review on MAPK: a promising therapeutic target in cancer. Cancers. 2019;11(10):1618.

43. Yuan J, Dong X, Yap J, Hu J. The MAPK and AMPK signalings: interplay and implication in targeted cancer therapy. Journal of hematology & oncology. 2020;13(1):113.

44. Bahar ME, Kim HJ, Kim DR. Targeting the RAS/RAF/MAPK pathway for cancer therapy: from mechanism to clinical studies. Signal transduction and targeted therapy. 2023;8(1):455.

45. Song W, Kir S, Hong S, Hu Y, Wang X, Binari R, et al. Tumor-derived ligands trigger tumor growth and host wasting via differential MEK activation. Developmental Cell. 2019;48(2):277–86. e6.

46. Read RD. Pvr receptor tyrosine kinase signaling promotes post-embryonic morphogenesis, and survival of glia and neural progenitor cells in Drosophila. Development. 2018;145(23):dev164285.

47. Ashton-Beaucage D, Lemieux C, Udell CM, Sahmi M, Rochette S, Therrien M. The Deubiquitinase USP47 Stabilizes MAPK by Counteracting the Function of the N-end Rule ligase POE/UBR4 in Drosophila. PLoS biology. 2016;14(8):e1002539.

48. Alvarez-Ochoa E, Dong Q, Truong H, Cheng LY. Tumour-derived gliogenesis sustains dedifferentiation-dependent tumour growth in the Drosophila CNS. bioRxiv. 2024:2024.12.23.630170.

49. Bailey AP, Koster G, Guillermier C, Hirst EM, MacRae JI, Lechene CP, et al. Antioxidant role for lipid droplets in a stem cell niche of Drosophila. Cell. 2015;163(2):340–53.

50. Perochon J, Yu Y, Aughey GN, Medina AB, Southall TD, Cordero JB. Dynamic adult tracheal plasticity drives stem cell adaptation to changes in intestinal homeostasis in Drosophila. Nature cell biology. 2021;23(5):485–96.

51. van den Ameele J, Brand AH. Neural stem cell temporal patterning and brain tumour growth rely on oxidative phosphorylation. Elife. 2019;8:e47887.

52. Vander Heiden MG, Cantley LC, Thompson CB. Understanding the Warburg effect: the metabolic requirements of cell proliferation. science. 2009;324(5930):1029–33.

53. Tufail M, Jiang C-H, Li N. Altered metabolism in cancer: insights into energy pathways and therapeutic targets. Molecular cancer. 2024;23(1):203.

54. Grifoni D, Sollazzo M, Fontana E, Froldi F, Pession A. Multiple strategies of oxygen supply in Drosophila malignancies identify tracheogenesis as a novel cancer hallmark. Scientific reports. 2015;5(1):9061.

55. Campbell K, Rossi F, Adams J, Pitsidianaki I, Barriga FM, Garcia-Gerique L, et al. Collective cell migration and metastases induced by an epithelial-to-mesenchymal transition in Drosophila intestinal tumors. Nature communications. 2019;10(1):2311.

56. Misra T, Baccino-Calace M, Meyenhofer F, Rodriguez-Crespo D, Akarsu H, Armenta-Calderón R, et al. A genetically encoded biosensor for visualising hypoxia responses in vivo. Biology open. 2017;6(2):296–304.

57. Wang C-W, Purkayastha A, Jones KT, Thaker SK, Banerjee U. In vivo genetic dissection of tumor growth and the Warburg effect. Elife. 2016;5:e18126.

58. Owusu-Ansah E, Song W, Perrimon N. Muscle mitohormesis promotes longevity via systemic repression of insulin signaling. Cell. 2013;155(3):699–712.

59. Huang K, Miao T, Chen Y, Dantas E, Sanford J, Asara JM, et al. Lipid metabolism of hepatocyte-like cells supports intestinal tumor growth in Drosophila. Nature Communications. 2026.

60. Ghosh AC, Tattikota SG, Liu Y, Comjean A, Hu Y, Barrera V, et al. Drosophila PDGF/VEGF signaling from muscles to hepatocyte-like cells protects against obesity. Elife. 2020;9:e56969.

61. Delandre C, McMullen JP, Marshall OJ. Membrane-bound flurophore-labelled vectors for Targeted DamID allow simultaneous profiling of expression domains and DNA binding. bioRxiv. 2020:2020.04. 17.045948.

62. Du L, Zhou A, Patel A, Rao M, Anderson K, Roy S. Unique patterns of organization and migration of FGF-expressing cells during Drosophila morphogenesis. Developmental biology. 2017;427(1):35–48.

63. Bossen J, Prange R, Kühle J-P, Künzel S, Niu X, Hammel JU, et al. Adult and larval tracheal systems exhibit different molecular architectures in Drosophila. International journal of molecular sciences. 2023;24(6):5628.

64. Forero MG, Kato K, Hidalgo A. Automatic cell counting in vivo in the larval nervous system of Drosophila. Journal of Microscopy. 2012;246(2):202–12.

65. Marshall OJ, Delandre C. Profiling Protein–DNA Interactions Cell-Type-Specifically with Targeted DamID. Chromatin: Methods and Protocols: Springer; 2022. p. 195–213.

66. Marshall OJ, Brand AH. damidseq_pipeline: an automated pipeline for processing DamID sequencing datasets. Bioinformatics. 2015;31(20):3371–3.

67. Marshall OJ. damidBind: an R/Bioconductor package for differential DamID analysis and data exploration. Bioinformatics. 2026;42(7):btag512.

