## Supplemental Files for "Glia forms a hypoxia-responsive niche that coordinates tracheal remodelling and neuroblast tumour growth"

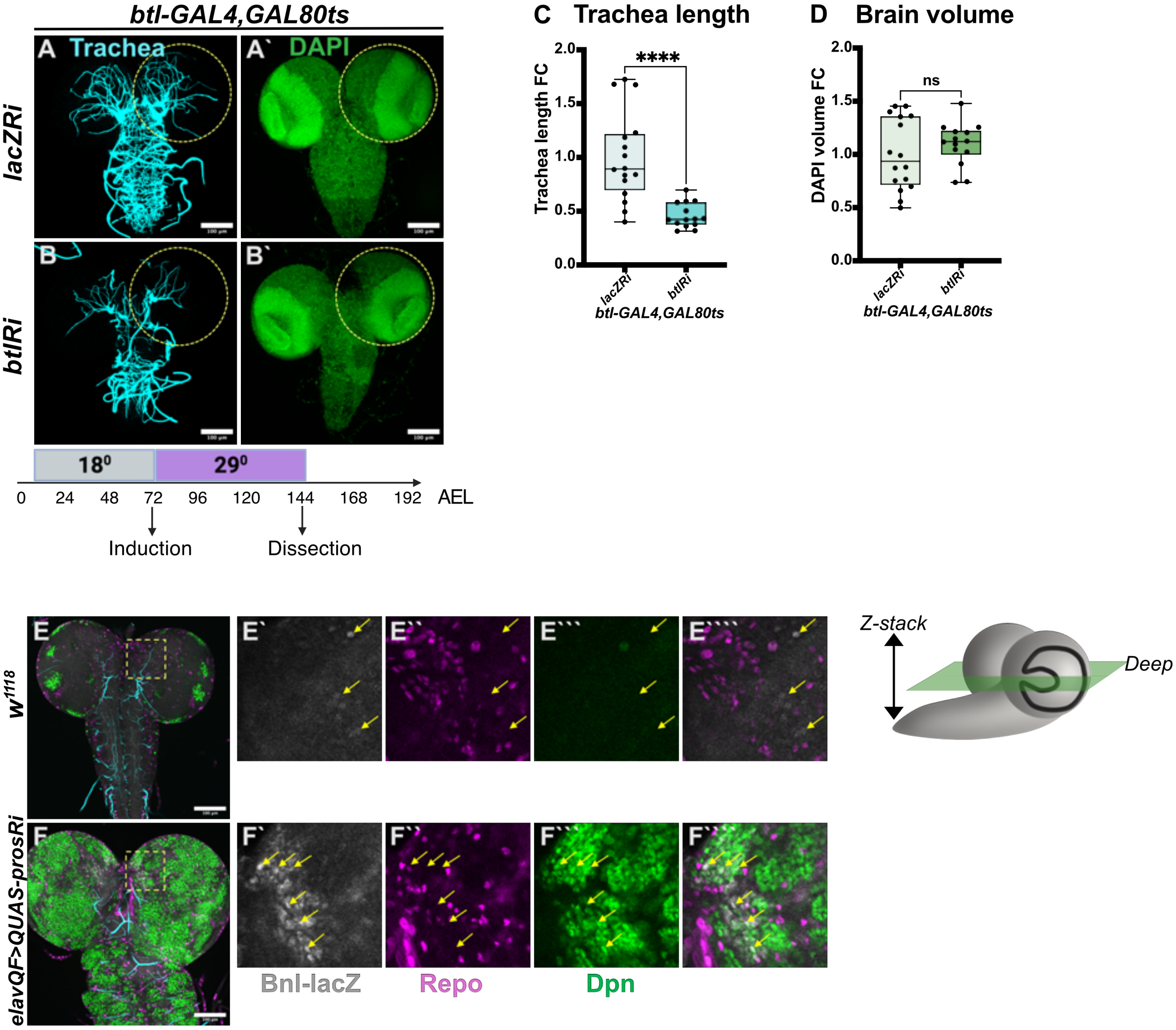


**Figure S1. Temporal tracheal Btl inhibition does not affect wild-type brain growth, and tumour expresses Bnl in the deep section of the brain.**

**(A–B`)** Representative maximum-projection images of WT CNSs with *btl-GAL4* expression of $lacZ^{Ri}$ or $btl^{Ri}$, trachea (cyan) and DAPI (green). Scale bar = 100 μm.

**(C)** Quantification of total tracheal length in $btl^{Ri}$ (normalised to $lacZ^{Ri}$) (n = 12, 12). Mann–Whitney test, (****) $p < 0.0001$.

**(D)** Quantification of DAPI volume in $btl^{Ri}$ (normalised to $lacZ^{Ri}$) (n = 12, 12). Mann–Whitney test, (ns) $p > 0.05$.

**(E-F)** Representative single deep section of $w^{1118}$ and $elav^{C155}QF>QUAS\text{-}pros^{Ri}$ brains stained for *bnl-lacZ* (grey), Repo (magenta) and Dpn (green). Scale bar = 100 μm.

**(E`–E````, F`–F````)** Zoomed-in images of the boxed areas in E–F, showing *bnl-lacZ* (grey), Repo (magenta) and Dpn (green). Arrows indicate $bnl\text{-}lacZ^+$ $Dpn^+$ cells.

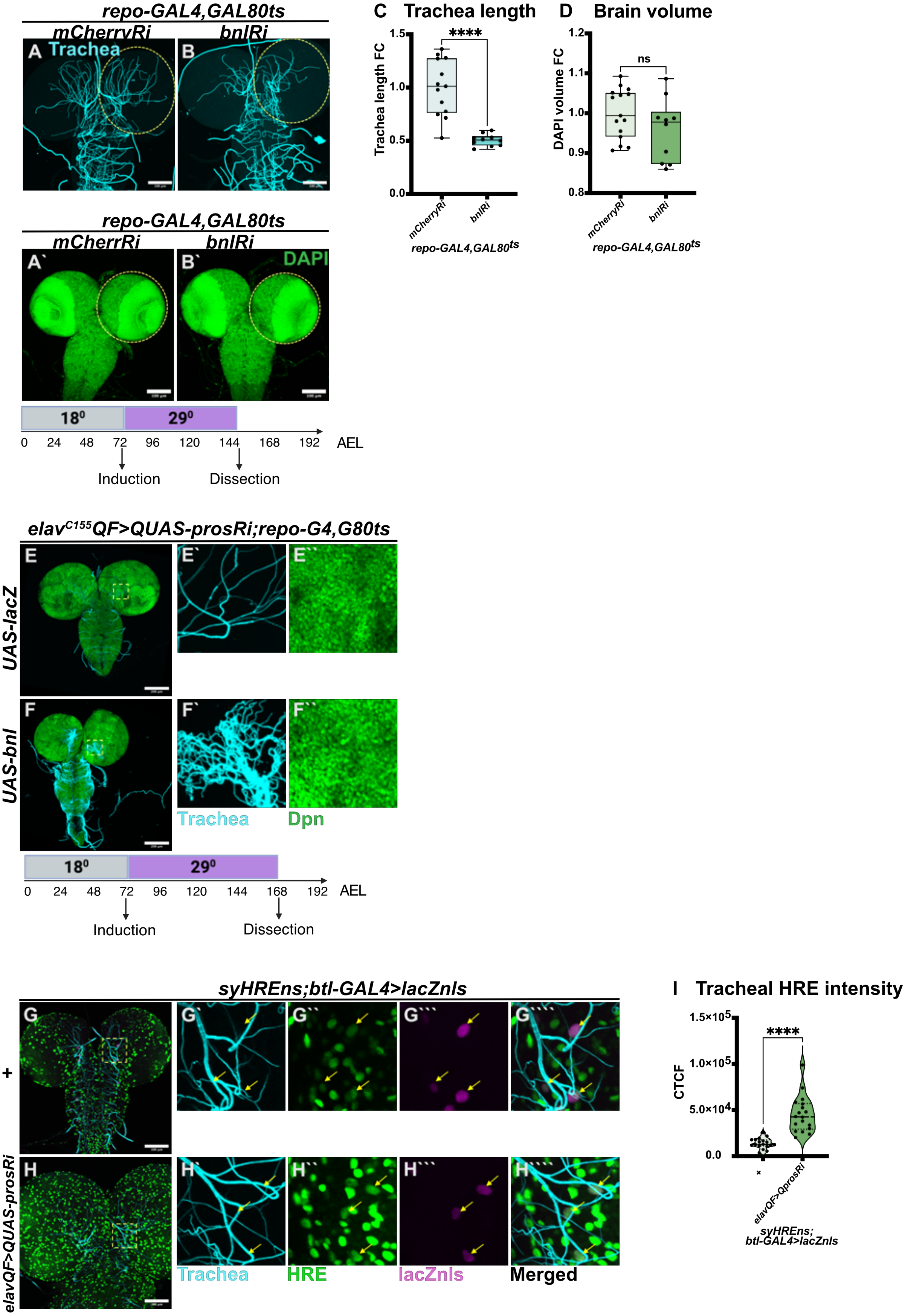


repo-GAL4,GAL80ts
mCherryRi
bnlRi
A
Trachea
B
100 µm
100 µm
repo-GAL4,GAL80ts
mCherrRi
bnlRi
A`
B`
DAPI
100 µm
100 µm
$18^0$
$29^0$
0 24 48 72 96 120 144 168 192 AEL
Induction
Dissection
C Trachea length
Trachea length FC
1.5
1.0
0.5
0.0
****
mCherryRi
bnlRi
repo-GAL4,$GAL80^{ts}$
D Brain volume
DAPI volume FC
1.2
1.1
1.0
0.9
0.8
ns
mCherryRi
bnlRi
repo-GAL4,$GAL80^{ts}$
$elav^{C155}$QF>QUAS-prosRi;repo-G4,G80ts
UAS-lacZ
E
E`
E``
UAS-bnl
F
F`
F``
Trachea
Dpn
$18^0$
$29^0$
0 24 48 72 96 120 144 168 192 AEL
Induction
Dissection
syHREns;btl-GAL4>lacZnls
+
G
G`
G``
G```
G````
elavQF>QUAS-prosRi
H
H`
H``
H```
H````
Trachea
HRE
lacZnls
Merged
I Tracheal HRE intensity
CTCF
$1.5×10^5$
$1.0×10^5$
$5.0×10^4$
0.0
****
+
elavQF>QprosRi
syHREns;
btl-GAL4>lacZnls

### Figure S2. Temporal glial Bnl inhibition does not affect wild-type brain growth, tumour Bnl overexpression causes defective neural development, and tumour brain shows elevated HRE activity in tracheal cells

**(A–B`)** Representative maximum-projection images of wild-type CNSs with *repo-GAL4* expression of $mCherry^{Ri}$ or $bnl^{Ri}$, showing trachea (cyan) and stained for DAPI (green). Scale bar = 100 μm.

**(C)** Quantification of total tracheal length in $bnl^{Ri}$ (normalised to $mCherry^{Ri}$) (n = 13, 10). Welch’s t-test, (****) $p < 0.0001$.

**(D)** Quantification of DAPI volume in $bnl^{Ri}$ (normalised to $mCherry^{Ri}$) (n = 10, 12). Mann–Whitney test, (ns) $p > 0.05$.

**(E–F)** Representative maximum projection images of $elav^{C155}$*QF>QUAS-*$pros^{Ri}$ tumour brain with *repo-GAL4* expression of *UAS-lacZ* or *UAS-bnl*, trachea (cyan) and Dpn (green). Scale bar = 200 μm.

**(E`–E``, F`–F``)** Zoomed-in images of the boxed areas in E–F, showing trachea (cyan), and Dpn (green).

**(G-H)** Representative maximum projection (5 slices) confocal image of $w^{1118}$ and $elav^{C155}$*QF>QUAS-*$pros^{Ri}$ tumour brain lobes, trachea (cyan), *syHREns* (green) and *btl-lacZnls* (magenta). Scale bar = 100μm.

**(G`-G````, H`-H````)** Zoomed-in images of the boxed areas in G–H. Yellow arrows indicate $HRE^+$ btl-$lacZnls^+$ cells.

(**F**) Quantification of HRE intensity of btl-lacZnls+ (tracheal cells) in $w^{1118}$ (n=18, 6 brains) and $elav^{C155}$*QF>QUAS-*$pros^{Ri}$ brains (n=18, 6 brains). Mann-Whitney test, (****) $p<0.0001$.

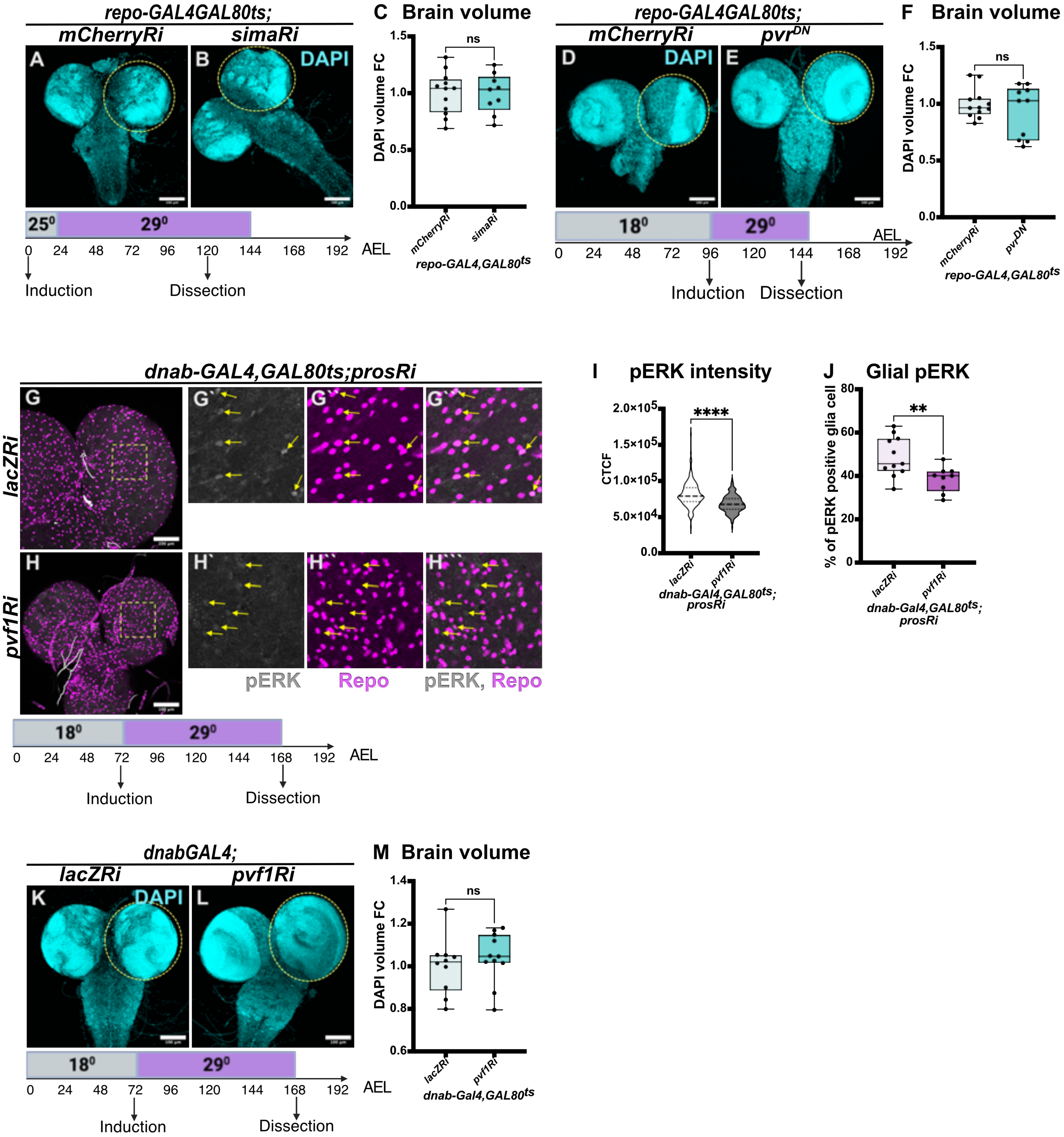


**Fig. S3. Temporal inhibition of glial specific Sima, Erk and Pvr, and NB specific inhibition of pvf1 does not affect wildtype brain growth. Tumour-secreted Pvf1 promotes ERK signalling in glial cells of *pros* tumour brains.**

**(A–B)** Representative maximum-projection images of wild-type CNSs with *repo-GAL4* expression of $mCherry^{Ri}$ or $sima^{Ri}$, stained for DAPI (cyan). Scale bar = 100 μm.

**(C)** Quantification of DAPI volume in $sima^{Ri}$ (normalised to $mCherry^{Ri}$) (n = 12, 9). Welch’s t-test, (ns) $p > 0.05$.

**(D–E)** Representative maximum-projection images of wild-type CNSs with *repo-GAL4* expression of $mCherry^{Ri}$ or $pvr^{DN}$, stained for DAPI (cyan). Scale bar = 100 μm.

**(F)** Quantification of DAPI volume in $pvr^{DN}$ (normalised to $mCherry^{Ri}$) (n = 12, 10). Welch’s t-test, (ns) $p > 0.05$.

**(G–H)** Representative maximum-projection images of *dnab-GAL4>UAS-*$pros^{Ri}$ tumour brains with $lacZ^{Ri}$ or $pvf1^{Ri}$ expression. Scale bar = 100 μm.

**(G`-G``` and H`–H```)** Zoomed-in images of the boxed areas in G–H, showing pERK (G` and H`, grey), Repo (G`` and H``, magenta) and merged images (G``` and H```). Arrows indicate reduced pERK intensity in H′ compared with G′.

**(I)** Quantification of pERK intensity in $Repo^+$ cells in *dnab-GAL4>UAS-*$pros^{Ri}$ tumour brains with $lacZ^{Ri}$ (n = 220, 11 brain lobes) or $pvf1^{Ri}$ expression (n = 180, 9 brain lobes). Mann–Whitney test, (****) $p < 0.0001$.

**(J)** Percentage of $Repo^+$ glial cells expressing pERK (n = 11, 9). Mann–Whitney test, (*) $p < 0.05$.

**(K–L)** Representative maximum-projection images of wild-type CNSs with *dnab-GAL4* expression of $lacZ^{Ri}$ or $pvf1^{Ri}$, stained for DAPI (cyan). Scale bar = 100 μm.

**(M)** Quantification of Dpn volume in $pvf1^{Ri}$ (normalised to $lacZ^{Ri}$) (n = 10, 11). Mann–Whitney test, (ns) $p > 0.05$.

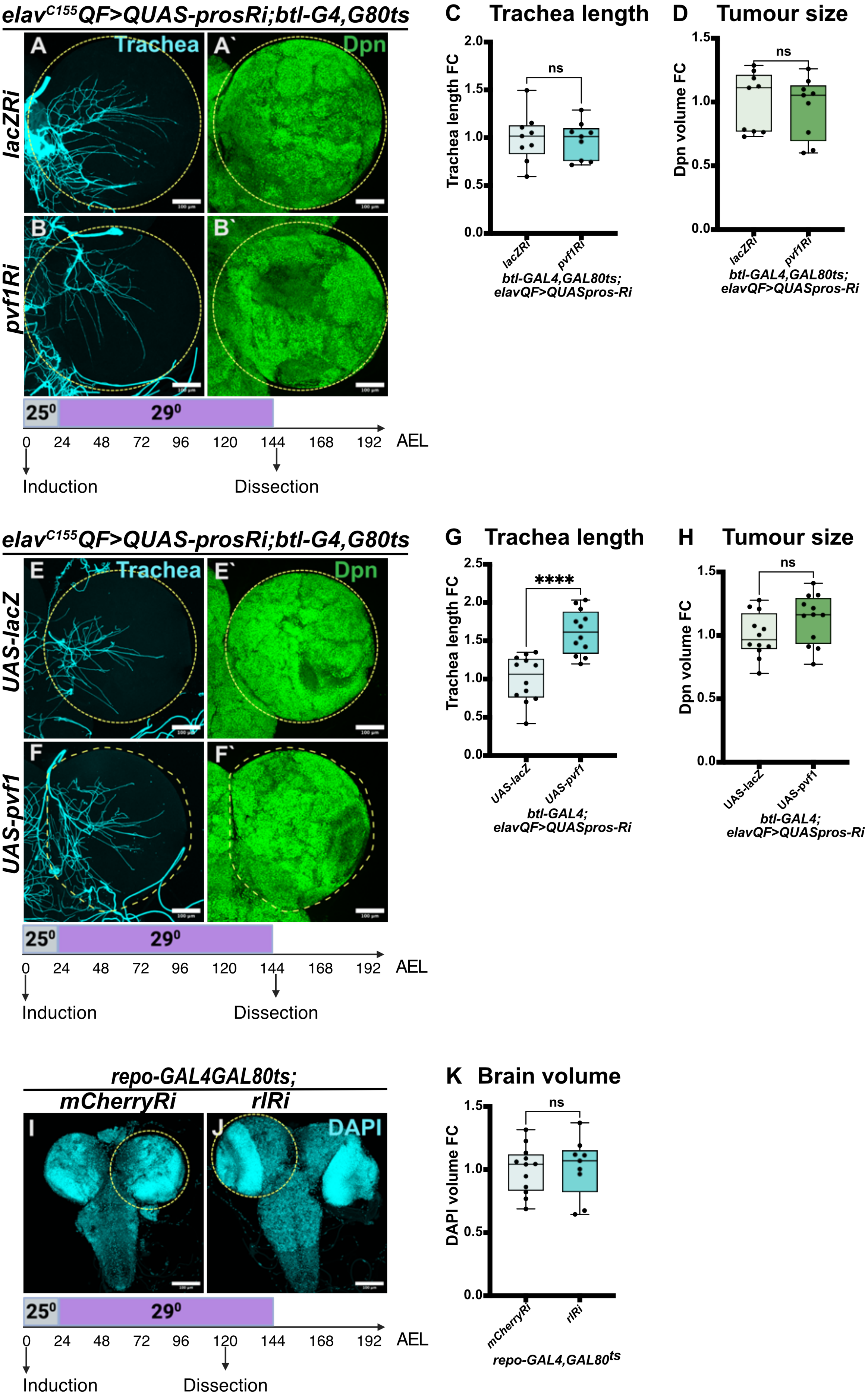

elav^C155 QF>QUAS-prosRi;btl-G4,G80ts
A Trachea
A` Dpn
lacZRi
100 µm
100 µm
B
B`
pvf1Ri
100 µm
100 µm
25⁰
29⁰
0 24 48 72 96 120 144 168 192 AEL
Induction
Dissection
C Trachea length
Trachea length FC
2.0
1.5
1.0
0.5
0.0
ns
lacZRi
pvf1Ri
btl-GAL4,GAL80ts;
elavQF>QUASpros-Ri
D Tumour size
Dpn volume FC
1.5
1.0
0.5
0.0
ns
lacZRi
pvf1Ri
btl-GAL4,GAL80ts;
elavQF>QUASpros-Ri
elav^C155 QF>QUAS-prosRi;btl-G4,G80ts
E Trachea
E` Dpn
UAS-lacZ
100 µm
100 µm
F
F`
UAS-pvf1
100 µm
100 µm
25⁰
29⁰
0 24 48 72 96 120 144 168 192 AEL
Induction
Dissection
G Trachea length
Trachea length FC
2.5
2.0
1.5
1.0
0.5
0.0
****
UAS-lacZ
UAS-pvf1
btl-GAL4;
elavQF>QUASpros-Ri
H Tumour size
Dpn volume FC
1.5
1.0
0.5
0.0
ns
UAS-lacZ
UAS-pvf1
btl-GAL4;
elavQF>QUASpros-Ri
repo-GAL4GAL80ts;
mCherryRi
rlRi
I
J DAPI
100 µm
100 µm
25⁰
29⁰
0 24 48 72 96 120 144 168 192 AEL
Induction
Dissection
K Brain volume
DAPI volume FC
1.5
1.0
0.5
0.0
ns
mCherryRi
rlRi
repo-GAL4,GAL80^ts

**Fig. S4. Pros tumour growth is unaffected by altered tracheal Pvf1.**

**(A–B′)** Representative maximum-projection images of $elav^{C155}QF>QUAS\text{-}pros^{Ri}$ tumour brains with *btl-GAL4* expression of $lacZ^{Ri}$ or $pvf1^{Ri}$, trachea (cyan) and Dpn (green). Scale bar = 100μm.

**(C)** Quantification of total tracheal length in $pvf1^{Ri}$ (normalised to $lacZ^{Ri}$) (n = 9, 9). Welch’s t-test, (ns) $p > 0.05$.

**(D)** Quantification of Dpn volume (tumour size) in $pvf1^{Ri}$ (normalised to $lacZ^{Ri}$) (n = 9, 9). Welch’s t-test, (ns) $p > 0.05$.

**(E–F′)** Representative maximum-projection images of $elav^{C155}QF>QUAS\text{-}pros^{Ri}$ tumour brains with *btl-GAL4* expression of *UAS-lacZ* or *UAS-pvf1*, trachea (cyan) and Dpn (green). Scale bar = 100μm.

**(G)** Quantification of total tracheal length in *UAS-pvf1* (normalised to *UAS-lacZ*) (n = 12, 12). Mann–Whitney test, (****) $p < 0.0001$.

**(H)** Quantification of Dpn volume (tumour size) in *UAS-pvf1* (normalised to *UAS-lacZ*) (n = 12, 12). Mann–Whitney test, (ns) $p > 0.05$.

**(I–J)** Representative maximum-projection images of wild-type CNSs with *repo-GAL4* expression of $mCherry^{Ri}$ or $rl^{Ri}$, stained for DAPI (cyan). Scale bar = 100 μm.

**(K)** Quantification of DAPI volume in $rl^{Ri}$ (normalised to $mCherry^{Ri}$) (n = 12, 9). Welch’s t-test, (ns) $p > 0.05$.

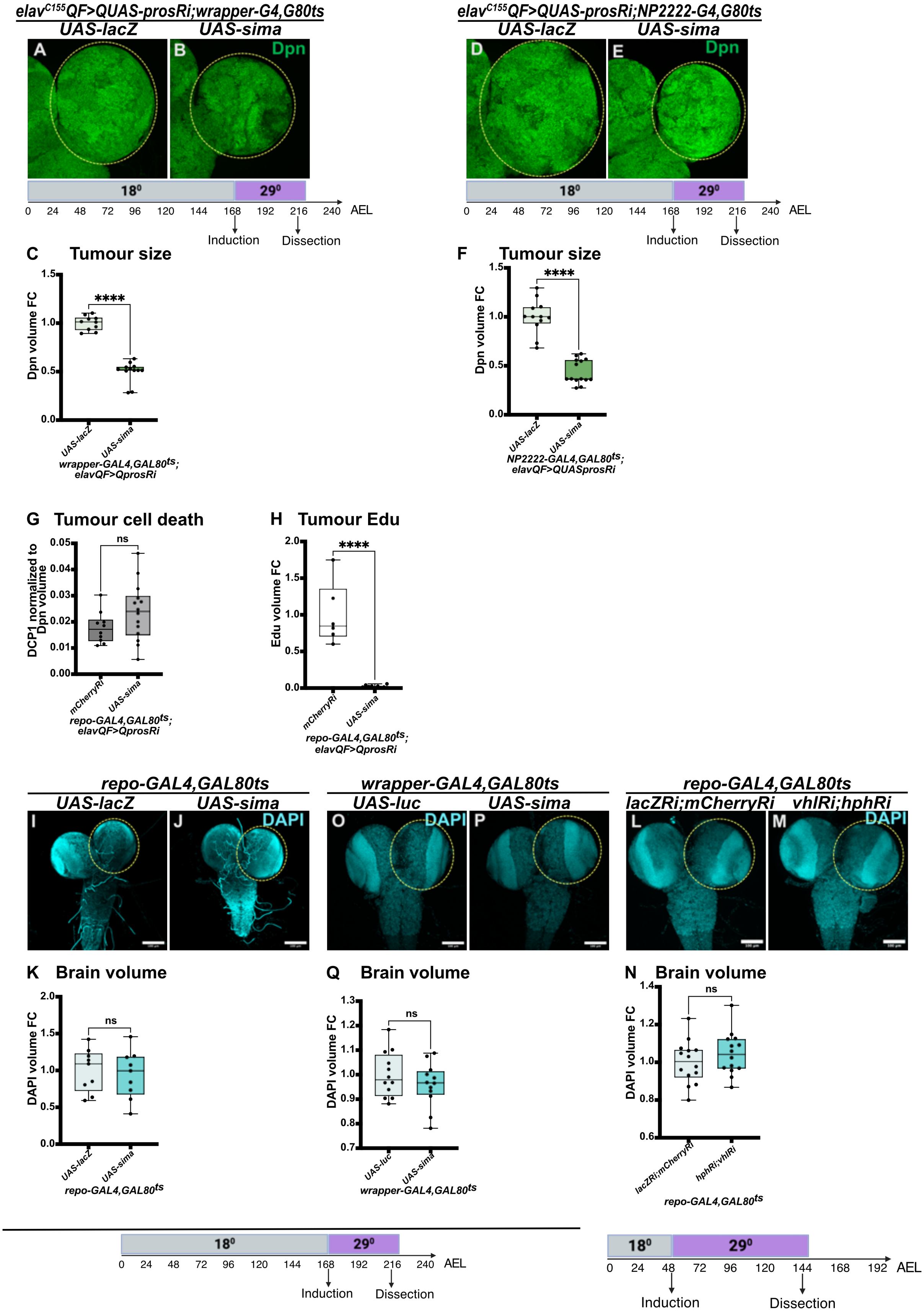


**Fig. S5. Cortex glia-specific Sima overexpression reduces tumour growth; temporal glial specific manipulation of hypoxia signalling does not alter WT brain growth**

**(A–B)** Representative maximum-projection images of $elav^{C155}QF>QUAS\text{-}pros^{Ri}$ tumour brains with *wrapper-GAL4* expression of *UAS-lacZ* or *UAS-sima*, stained for Dpn (green). Scale bar = 100 μm.

**(C)** Quantification of Dpn volume (tumour size) in $elav^{C155}QF>QUAS\text{-}pros^{Ri}$ tumour brains with *wrapper-GAL4* expression *UAS-sima* (normalised to *UAS-lacZ*) (n = 10, 12). Mann–Whitney test, (****) $p < 0.0001$.

**(D–E)** Representative maximum-projection images of $elav^{C155}QF>QUAS\text{-}pros^{Ri}$ tumour brains with *NP2222-GAL4* expression of *UAS-lacZ* or *UAS-sima*, stained for Dpn (green). Scale bar = 100 μm.

**(F)** Quantification of Dpn volume (tumour size) in $elav^{C155}QF>QUAS\text{-}pros^{Ri}$ tumour brains with *NP2222-GAL4* expression *UAS-sima* (normalised to *UAS-lacZ*) (n = 12, 14). Mann–Whitney test, (****) $p < 0.0001$.

**(G)** Quantification of DCP1 volume normalized to Dpn volume in $elav^{C155}QF>QUAS\text{-}pros^{Ri}$ tumour brains with *repo-GAL4* expression of *UAS-sima* (normalised to $UAS\text{-}mCherry^{Ri}$) (n = 10, 14). Mann–Whitney test, (ns) $p > 0.05$.

**(H)** Quantification of EdU volume in $elav^{C155}QF>QUAS\text{-}pros^{Ri}$ tumour brains with *repo-GAL4* expression of *UAS-sima* (normalised to $UAS\text{-}mCherry^{Ri}$) (n = 6, 10). Mann–Welch test, (****) $p < 0.0001$.

**(I–J)** Representative maximum-projection images of WT brains with $repo\text{-}GAL4;GAL80^{ts}$ expression of *UAS-lacZ* or *UAS-sima*, stained for DAPI (cyan). Scale bar = 100 μm.

**(K)** Quantification of DAPI volume in *UAS-sima* (normalised to UAS-*lacZ*) (n = 9, 9). Welch’s t-test, (ns) $p > 0.05$.

**(L–M)** Representative maximum-projection images of WT brains with $repo\text{-}GAL4;GAL80^{ts}$ expression of $lacZ^{Ri}$; $mCherry^{Ri}$ or $vhl^{Ri};hph^{Ri}$, stained for DAPI (cyan). Scale bar = 100 μm.

**(N)** Quantification of DAPI volume in $vhl^{Ri};hph^{Ri}$ (normalised to $lacZ^{Ri};mCherry^{Ri}$) (n = 14, 14). Welch’s t-test, (ns) $p > 0.05$.

**(O–P)** Representative maximum-projection images of WT brains with $wrapper\text{-}GAL4;GAL80^{ts}$ expression of *UAS-luc* or *UAS-sima*, DAPI (cyan). Scale bar = 100 μm.

**(Q)** Quantification of DAPI volume in *UAS-sima* (normalised to *UAS-luc*) (n = 12, 12). Mann–Whitney test, (ns) $p > 0.05$.
